# Can phenotypic pigmentation predict seed chemistry and vice versa? Bidirectional prediction of pigmentation and seed chemistry in Ghanaian cowpea using machine learning

**DOI:** 10.64898/2026.12.17.774999

**Authors:** Henry. K. Mensah, Ralieva A.K. Norety, Isaac. K. Asante

**Author notes:** Corresponding author (HKM). These authors contributed equally to this work.

## Abstract

Visible pigmentation offers a potentially inexpensive, non-destructive approach to screening cowpea (*Vigna unguiculata* (L.) Walp.) germplasm for nutritional and phytochemical traits. However, the extent to which organ pigmentation predicts seed chemical composition and, conversely, seed chemistry predicts pigmentation remains poorly understood. This study evaluated the bidirectional predictive relationships between six morphological pigmentation traits and 20 seed chemical measurements in 51 Ghanaian cowpea accessions originating from six agroecological zones. Seed measurements comprised crude protein, nine minerals, nine phenolic and flavonoid assay indices, and antioxidant activity. Multivariate analyses, permutation tests and machine learning models were employed to characterise diversity, assess associations and evaluate predictive performance using repeated cross-validation and leave-one-zone-out validation. Among 120 pigmentation–chemical trait comparisons, only the association between leaf colour and seed zinc remained significant after multiple-testing correction (*q* = 0.017). Ridge regression using all six pigmentation traits reduced prediction error by 25.6% for magnesium and 16.1% for potassium relative to the training-set mean. Seed coat and petiole colours contributed most to magnesium and potassium prediction accuracy, respectively. Conversely, support vector classification using all 20 chemical measurements achieved 63.8% balanced accuracy for leaf colour against a three-class baseline of 33.3%. When entire agroecological zones were withheld, magnesium and potassium prediction error reductions were 25.1% and 4.3%, respectively, while leaf colour classification accuracy declined to 50.0%. Conditional bootstrap intervals for both mineral prediction improvements included zero, indicating uncertainty in performance estimates. These findings suggest that morphological pigmentation may support targeted screening for seed magnesium and potassium, although its predictive value varies among chemical constituents. Independent validation across environments and larger germplasm collections is required before incorporating colour-based screening into cowpea breeding and biofortification programmes.

## 1.0 Introduction

Cowpea (Vigna unguiculata (L.) Walp.) is an annual grain legume and one of the most important pulse crops cultivated extensively across sub-Saharan Africa and other semi-arid regions of the world [1]. Valued for its high grain protein content (approximately 25%), alongside essential vitamins and minerals, cowpea plays a vital role in both human and livestock nutrition [1–3]. The crop is utilized in diverse culinary forms: young leaves, green pods, and immature seeds are consumed as vegetables, whereas dry mature seeds are incorporated into a wide range of staple food preparations [1]. Structurally, the cowpea seed comprises the cotyledons, germ, and a protective seed coat containing the testa and hilum [4]. Beyond the grain, cowpea haulms contain 15–17% highly digestible protein, making them a valuable fodder resource for livestock [3]. Furthermore, through symbiotic biological nitrogen fixation in its root nodules, cowpea enhances soil fertility and performs reliably in nutrient-poor soils [1, 5]. Nutritionally, cowpea seed protein is rich in lysine and tryptophan relative to cereal grains, though it remains limiting in the sulfur-containing amino acids methionine and cystine compared to animal protein; consequently, it serves as a critical nutritional complement to cereal-based diets and an affordable extender of animal protein [1].

Despite its high nutritional value, the utilization and nutrient bioavailability of cowpea seeds are constrained by anti-nutritional factors, notably trypsin inhibitors, flatulence-inducing oligosaccharides, and phenolic compounds [1, 6]. Among these, phenolic compounds—and condensed tannins in particular—bind dietary proteins and essential minerals, reducing their solubility, enzymatic digestibility, and intestinal absorption [1]. Traditional household and industrial processing methods, including dehulling, soaking, thermal treatment, and fermentation, effectively reduce these anti-nutritional constituents [1, 6]. At the same time, phenolic compounds confer substantial agronomic and health benefits. Naturally concentrated within the seed coat [4, 7], they form a primary physical and chemical barrier against oxidative stress and microbial pathogens, imparting strong antioxidant and antimicrobial properties to the seed [8]. In addition, plant phenolics have been widely documented to exhibit antibacterial, anticarcinogenic, antimutagenic, and antiviral activities.

Amid recurring global food crises, maximizing the nutritional potential of resilient and under-exploited legume crops has become increasingly urgent. In several regions of Africa, rapid population growth, socio-political conflicts, and food import constraints have exacerbated food insecurity and malnutrition, disproportionately affecting children, pregnant women, and nursing mothers. Leguminous crops have garnered renewed research focus because of their dense protein content, moderate energy yield, and ecological adaptability [1], contributing roughly 18% of global dietary protein supplies. Although Vigna unguiculata is widely cultivated and consumed, conventional breeding programs have historically prioritized agronomic yield and pest resistance while largely overlooking seed mineral and phytochemical composition during cultivar selection.

Recent advances in seed biochemistry and genetics have demonstrated that cowpea seed coat pigmentation—spanning white, cream, brown, red, and black phenotypes—is governed by specialized flavonoid and anthocyanin biosynthetic pathways regulated by key MYB transcription factor clusters and structural loci [4, 9, 10]. Quantitative profiling confirms that darker, pigmented cowpea seed coats accumulate substantially higher concentrations of anthocyanins, condensed tannins, and total polyphenols within the palisade epidermis and hypodermis compared to white-seeded accessions [4, 7, 11, 12]. Concurrently, rapid progress in high-throughput seed phenotyping and machine learning has transformed germplasm evaluation by enabling non-destructive, scalable prediction of complex seed traits from optical, colorimetric, and spectral data [13–15]. In cowpea specifically, multichannel imaging, custom near-infrared spectroscopy calibrations, and digital RGB image analysis coupled with supervised learning algorithms—including partial least squares regression, artificial neural networks, and support vector machines—have successfully quantified internal seed composition, dissected color loci, and discriminated genotypes [9, 13–15]. However, while visible pigmentation and internal seed chemistry are biologically coupled, most studies examine either genetic/visual seed coat variation or analytical chemistry in isolation, leaving the bidirectional predictive capacity between morphological pigmentation and multivariate seed chemical profiles largely unexplored across diverse agroecological germplasm.

Because phenolic compounds and associated secondary metabolites are localized primarily in the seed coat and directly govern testa coloration, visible pigmentation traits offer a promising, non-destructive proxy for underlying biochemical composition—and conversely, seed chemical profiles may reflect distinct pigmentation phenotypes. Accordingly, this study characterizes morphological pigmentation traits and seed chemical diversity across 51 Ghanaian cowpea accessions, determines statistical and structural associations between pigmentation traits and seed chemical constituents, and evaluates the bidirectional predictive capacity of machine learning models to estimate seed chemistry from individual and combined pigmentation traits as well as to discriminate distinct pigmentation phenotypes from seed chemical profiles. In addition, we identify the key morphological and biochemical predictors driving these bidirectional relationships and assess the influence of agroecological origin on model performance, providing a scalable framework for rapid germplasm screening to support biofortification and combat malnutrition and food insecurity.

## 2.0 Materials and methods

### 2.1 Experimental site, material and design

Fifty-one (51) cowpea accessions from 5 Ghanaian markets, 15 regions and 5 agroecological zones of Ghana obtained from the Plant Genetic Resources Research Institute at Bunso, Ghana. (Fig 1, Table 1). The experiment was conducted at an open field in the Department of Plant and Environmental Biology, University of Ghana from June 2026 to August 2026. The experimental area was within the coastal savannah ecological zone which is characterized by double maxima rainfall and dry season regimes. The major rainy season occurs between March and July while the minor season starts from September to November with the dry season occurring from December to March.. Augmented block design was used. The experimental field were ploughed and harrowed with a tractor. The field was lined and pegged and divided into blocks made up of five rows per block. Each accession was planted in a single row of eight seeding holes (eight plants in a row) in a block. A seed per hill were planted using intra row spacing of 100cm and 100cm between rows. Manual weeding was done occasionally on the site.

**Fig. 1.**
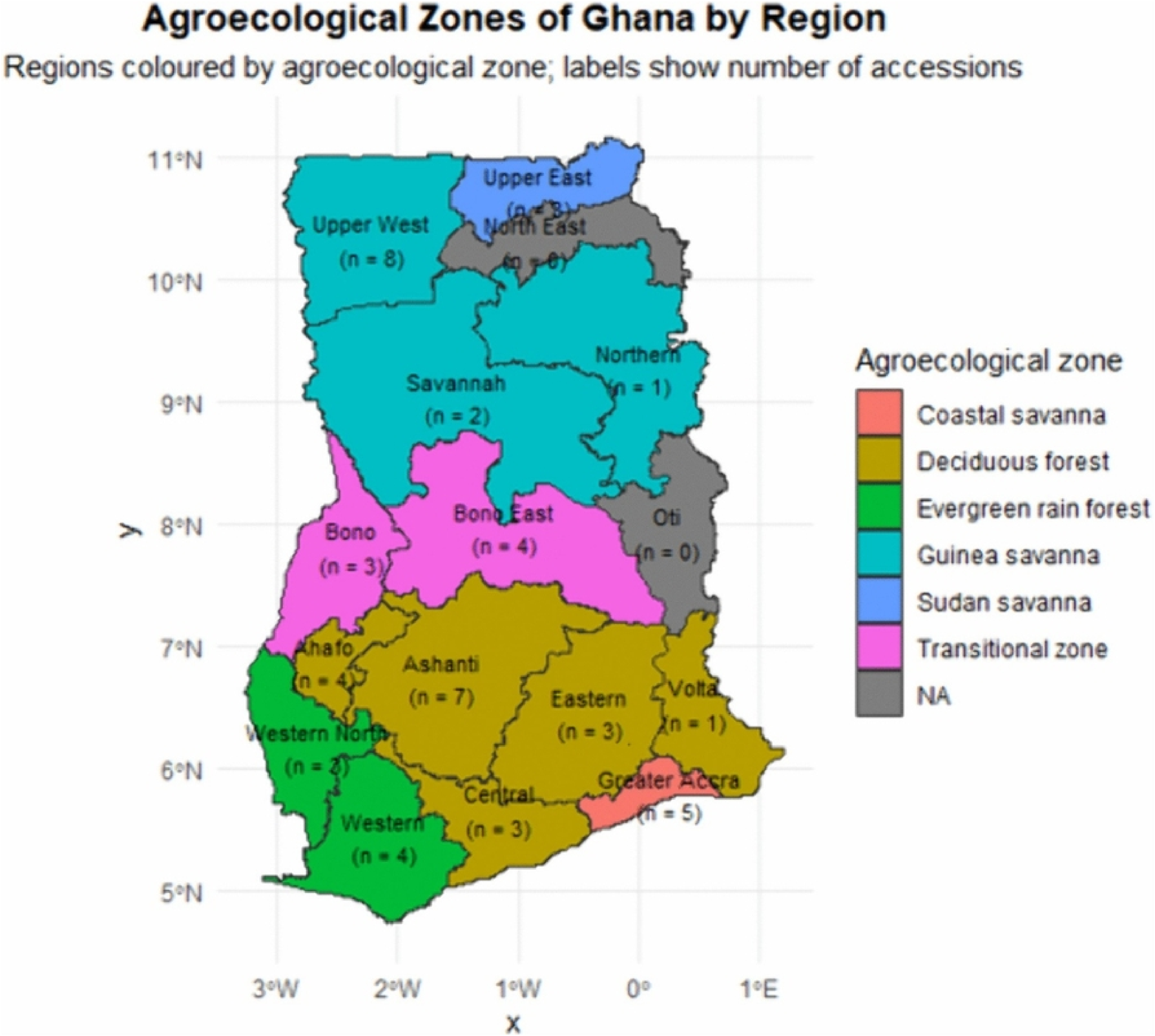
Regional origins and agroecological zones of 51 Ghanaian cowpea accessions.

**Table 1:** Accession identifiers, geographical origins and agroecological distribution of the 51 cowpea accessions evaluated.

| **Region** | **Agroecological zone** | **Accession** | **n** |
|---|---|---|---|
| Ahafo | Deciduous forest | M3A,M631,M632, M651 | 4 |
| Ashanti | Deciduous forest | GH2342, GH3678, GH3684, GH4025, GH4026, GH4027, GH4547 | 7 |
| Bono | Transitional zone | M242, M306, M326 | 3 |
| Bono East | Transitional zone | M328, M341, M344, M349 | 4 |
| Central | Deciduous forest | K01, K02, K03 | 3 |
| Eastern | Deciduous forest | GH2347, GH7182, GH7187 | 3 |
| Greater Accra | Coastal savanna | GH2274, GH4526, GH4530, GH4531, GH6065 | 5 |
| Northern | Guinea savanna | GH7228 | 1 |
| Savannah | Guinea savanna | M652, M723 | 2 |
| Upper West | Guinea savanna | GH2276, GH2307, GH2312, GH2314, GH2316, GH4767 | 3 |
| Upper East | Sudan savanna | GH7167, GH7172, GH7185, GH7220 | 6 |
| Upper East | Sudan savanna | GH7226 | 2 |
| Volta | Deciduous forest | GH7223 | 1 |
| Western | Evergreen rain forest | K08, K09, K10, M130 | 4 |
| Western North | Evergreen rain forest | M150, M152, M231 | 3 |

**Table 2:** Calibration equations for seven phenolic acid standards and two flavonol standards used in colorimetric assays of cowpea seed extracts.

| **Calibration standard** | **Equation** |
|---|---|
| **2,5-Dihydroxybenzoic acid** | y = 0.0027x − 0.109 |
| **Caffeic acid** | y = 0.0023x − 0.1291 |
| **Chlorogenic acid** | y = 0.0019x − 0.076 |
| **Gallic acid** | y = 0.0012x − 0.0065 |
| **Syringic acid** | y = 0.0019x − 0.0722 |
| **p-Coumaric acid** | y = 0.0014x + 0.0334 |
| **Vanillic acid** | y = 0.0019x − 0.0026 |
| **Rutin** | y = 0.007x + 0.062 |
| **Quercetin** | y = 0.0008x + 0.1099 |

### 2.2 Parameters studied

#### 2.2.1 Morphological characterization

Data were collected from accessions that survived to maturity and harvest. Both qualitative and quantitative traits were evaluated on an individual-plant basis using all surviving plants within each plot. The qualitative traits assessed included pigmentation and colour characteristics of the leaflets, stems, pods, and seeds. Specifically, seed coat colour, pod colour, petiole colour, leaf colour, peduncle colour, and pod tip colour were recorded. Characterization procedures and trait selection were guided by the Cowpea Descriptor developed by the International Plant Genetic Resources Institute [16], which served as the standard reference for evaluating the various morphological traits.

#### 2.2.2 Phytochemical studies

Twenty (20) cowpea seeds from each accession were pulverized. Crude protein and mineral contents for the 51 accessions were analyzed at the Ecological Laboratory, University of Ghana, Legon. Minerals and crude protein were tested in all.

##### Detection of crude protein and nitrogen

The sample digestion, distillation and titration were done using the Kjedahl method described in AOAC (2000).

Calculation of percentage nitrogen was done using the formula:

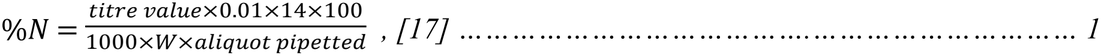

Where *N* represents nitrogen, *V* represents the extraction volume (100 ml) and *W* represents the weight of the powdered sample (0.1 g).

Percent crude protein was calculated by using the formula:

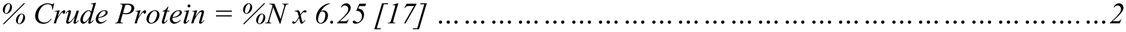

##### Detection of phosphorus

The procedure used was the Ascorbic acid method for testing phosphorus. Small volumes of samples were discharged into cuvettes and their absorbance was read using the spectrophotometer. From the absorbance read the percentage phosphorus was deduced as follows:

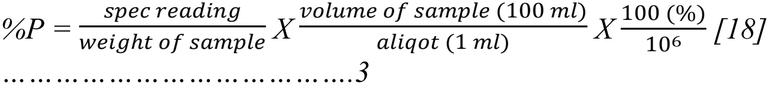

Where P= Phosphorus Spec reading= readings obtained from the spectrophotometer.

##### Detection of minerals

The mineral elements were detected by using the Atomic Absorption Spectrophotometer (AAS).Absorbance values for unknown samples are compared to calibration curves prepared by running known samples. The absorbance for all the accessions was used to calculate for the percentage concentrations of minerals using the formula:

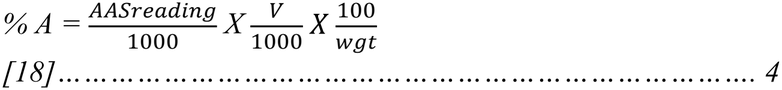

Where *A* represents the mineral, *V* represents volume of extract and *wgt* represents the weight of the powdered samples.

##### Polyphenolic compound analysis

Methanolic extracts from the cowpea flour for each accession were analyzed for phenolic compounds using the Folin-Ciocalteu method [19]. The absorbance at 765 nm was determined against the blank methanol using the visible spectrophotometer. The concentration for the phenolic compounds for each accession was determined from the standard curves of linear equations.

The modified aluminium chloride colorimetric procedure was used for the determination of flavonoid content in the cowpea samples. Measurement of absorbance of the solution for each accession was made at a wavelength of 425 nm for rutin and 415 nm for quercetin using the spectrophotometer. The concentration for individual flavonoid compound was calculated according to their respective standard curves and the results expressed as mg/l of extract. The standard curves used for the polyphenolic compounds are as follows:

##### Determination of antioxidant activities

An amount of 5 μl of DPPH solution was added to 100 μl of methanolic sample extracts. An amount of 1 ml of methanolic extract was added to 0.002% DPPH prepared solution. The same amount of sample extract was added to the standard solution to be tested separately. The resulting mixtures were allowed to stand in the dark for 20 minutes after which optical density was measured at 517 nm using spectrophotometer against methanol. Percentage inhibition was calculated from the optical density according to the formula given below

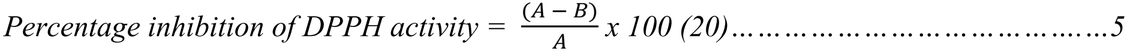

A denotes the absorbance of the DPPH control without extract and B the absorbance of the reaction mixture containing the extract [21].

### 2.3 Statistical analysis

Analyses were conducted in Python using pandas, NumPy, SciPy and scikit-learn [22]. The accession was the analytical unit. Each trait was averaged over three records per accession, except zinc for GH2342, for which two readings were available. The 20 seed variables comprised crude protein, nine minerals, nine colorimetric indices and DPPH inhibition. Nitrogen was redundant with protein and chlorophyll was treated separately. Flagged outliers were retained.

#### 2.3.1. Diversity and associations

We summarised pigmentation with category frequencies, diversity indices and multiple correspondence analysis. Spearman correlations, principal component analysis and Ward clustering described chemical variation. Permutation-based Kruskal–Wallis tests evaluated 120 organ–measurement pairs, followed by Holm-adjusted Dunn comparisons for leaf colour and zinc. We used Euclidean PERMANOVA on standardised measurements, examined dispersion separately and integrated the data blocks using multiple factor analysis and RV coefficients (Supplementary Methods S1–S8).

#### 2.3.2. Prediction in both directions

Ridge regression predicted each chemical response from six one-hot-encoded colour traits. Three repeats of five-fold cross-validation used three inner folds to select the penalty. Prediction skill was 100 × (1 − model mean squared error / training-mean baseline mean squared error), pooling held-out errors. Positive values indicate improvement over predicting the training mean.

For the reverse task, a class-weighted support vector machine (SVM) with a radial basis kernel predicted each organ’s colour from the 20 measurements. We used three repeats of stratified three-fold validation. Categories with fewer than three accessions were omitted for that organ only. Balanced accuracy was the mean recall across classes. Training partitions determined scaling. Both primary screens used 999 permutations with model refitting. Other algorithms were exploratory (Supplementary Methods S9–S11, S18).

#### 2.3.3. Stability, origin and selection

We assessed feature importance by permutation, omission and grouped linear SHAP values [23]. Fifty partitions assessed stability. Conditional 95% intervals used 10,000 accession resamples stratified by leaf colour, keeping predictions fixed. Each zone was withheld in turn to assess geographic transfer [24]. Within-zone permutations tested additive associations (9,999) and predictive gains (999). An exploratory index weighted protein, minerals, phenolic assay responses and DPPH equally. Fisher’s exact tests compared the top ten with the remaining accessions (Supplementary Methods S12–S16). We controlled the false discovery rate at 5% using Benjamini–Hochberg adjustment within specified test families [25]. Adjusted probabilities are denoted by *q*. Follow-up tests used the same collection and were exploratory (Supplementary Methods S17–S18).

## 3.0 Results

### 3.1. First step: Understanding the Diversity and Associations of Accessions and Traits

#### 3.1.1 Diversity and Associations in Morphological pigmentation

The 51 Ghanaian cowpea accessions had eight seed coat colours. Cream (17 accessions) and red (14) were the most frequent. Seed coat Shannon diversity was 1.72, equivalent to 5.60 equally frequent colours. Across the seed coat, petiole, leaf, peduncle, pod tip and pod, the accessions exhibited 44 distinct colour combinations. Petiole and peduncle colour were the only pair associated after adjustment for multiple testing (bias-corrected Cramér’s *V* = 0.363, *q* = 0.019). Seed coat colour contributed most to each of the first two dimensions of the multiple correspondence analysis, which together accounted for 21.9% of total inertia (S1–S4 Figs, S1 and S2 Tables).

#### 3.1.2 Diversity and associations among seed chemical traits

Crude protein ranged from 5.25% to 31.09%, and DPPH radical-scavenging activity ranged from 1.26% to 54.62% inhibition. Coefficients of variation ranged from 21.8% for the caffeic-acid-equivalent index to 127.2% for sodium. Sixteen of the 22 quantitative traits departed from normality at the adjusted threshold. The analysis included all observations flagged as potential outliers (S5 and S6 Figs, S3 and S4 Tables).

Of 190 pairs of seed chemical traits, 37 had significant Spearman correlations after Benjamini–Hochberg adjustment. Correlations among the seven phenolic acid indices ranged from 0.766 to 1.000. Four indices, expressed as 2,5-dihydroxybenzoic, caffeic, chlorogenic and syringic acid equivalents, ranked all 51 accessions identically. No individual measurement correlated significantly with DPPH inhibition after adjustment (S7 Fig, S5 Table).

The first five principal components explained 78.15% of the variance in the 20 standardised seed traits. PC1 explained 36.54%, with the seven phenolic acid indices accounting for 87.57% of the contribution to this component. PC2 (16.30%) contrasted nickel and crude protein with zinc, phosphorus and sodium. PC3 (10.61%) correlated most strongly with the rutin- and quercetin-equivalent indices. Seed coat colours overlapped on the first two components. K08 (brown), GH7167 (black-and-white patched) and K03 (red) had the three highest PC1 scores (S8 Fig, S6 Table).

Ward’s clustering placed GH6065, GH7167, K03 and K08 in one cluster and the remaining 47 accessions in a second cluster (mean silhouette coefficient = 0.400). Removing three redundant acid indices preserved all assignments (adjusted Rand index = 1.00). The four-accession cluster had higher means for all seven acid indices, including a 4.52-fold higher mean *p*-coumaric-acid-equivalent response, and lower mean DPPH inhibition. Its four accessions had four different seed coat colours. None of the six organ colours was associated with cluster membership after adjustment (Fig. 2, S7 Table).

**Fig. 2.**
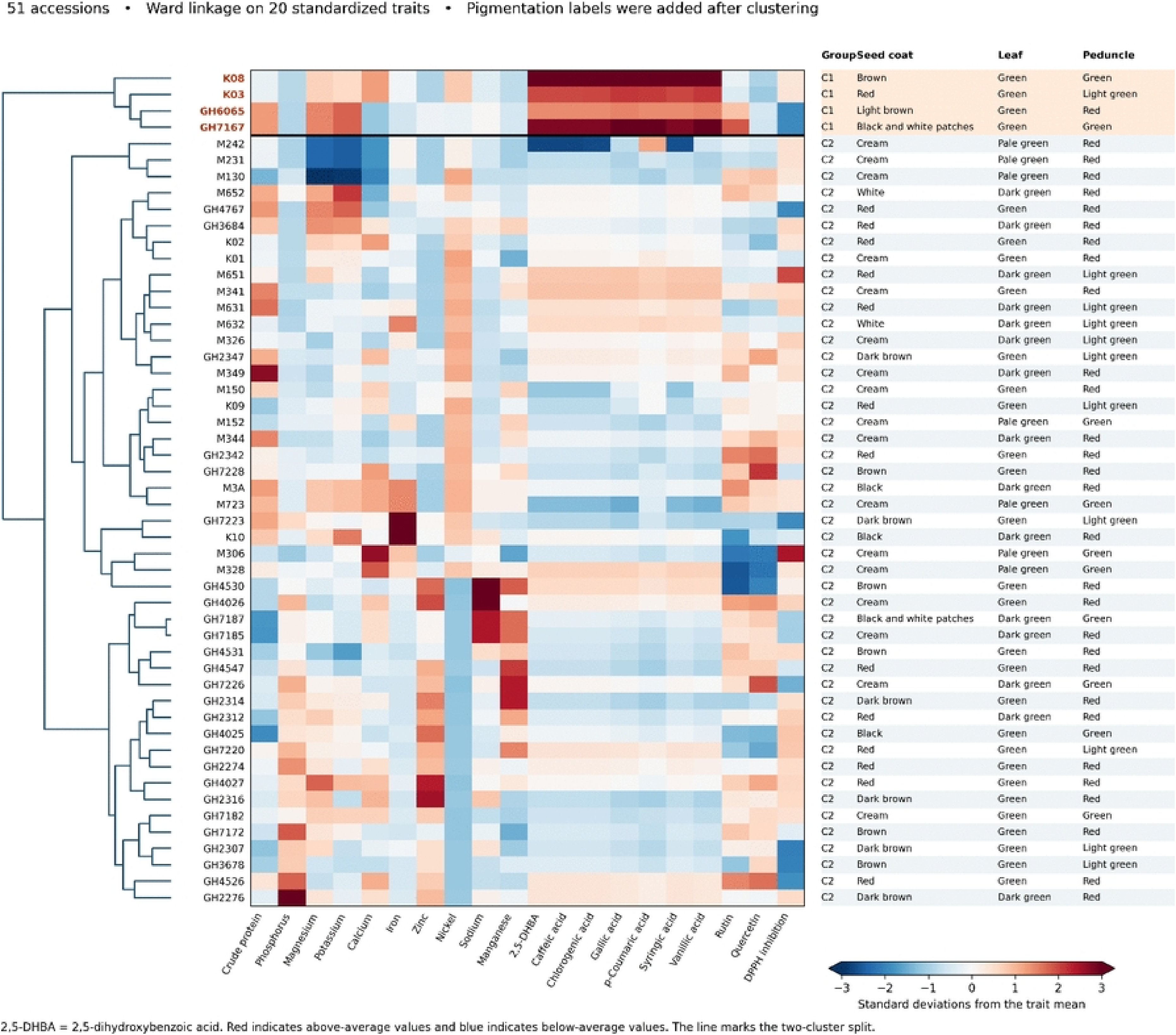
Ward’s hierarchical clustering of 51 Ghanaian cowpea accessions based on 20 standardised seed chemical traits. **Key.** Each row represents one accession and each heatmap column one seed chemical trait. Red indicates values above the trait mean, blue indicates values below it, and white indicates values near the mean. The scale is expressed in standard deviations. The dendrogram groups accessions using Euclidean distance and Ward’s linkage. The horizontal black line separates Cluster I (*n* = 4) from Cluster II (*n* = 47). Seed coat, leaf and peduncle colours were added after clustering. 2,5-DHBA denotes 2,5-dihydroxybenzoic acid.

### 3.2. Second step: Learning Predictions in both directions

#### 3.2.1 Uni- and multivariate associations between morphological pigmentation and seed chemical composition

Twelve of the 120 organ colour–chemical trait comparisons had unadjusted *p* < 0.05. Only the association between leaf colour and seed zinc met the adjusted threshold (*H* = 15.46, rank-based η² = 0.280, *q* = 0.017). Mean zinc values on the recorded scale were 0.01029 for green leaves (*n* = 29), 0.00585 for dark green leaves (*n* = 15) and 0.00084 for pale green leaves (*n* = 7). In pairwise comparisons, pale green differed from green (Holm-adjusted *p* < 0.001) and dark green (*p* = 0.048). The green–dark green comparison gave *p* = 0.068. The association persisted after exclusion of GH2342 and in a separate within-zone permutation test (*p* = 0.002) (Figs. 3 and 4, S8 Table). Leaf colour accounted for 10.9% of variation in the multivariate mineral profile (pseudo-F = 2.95, *q* = 0.045). Dispersion did not differ significantly among leaf colour groups (*p* = 0.348). Zone of origin accounted for 18.4% of mineral variation (*q* = 0.021). After zone was entered first, leaf colour accounted for an additional 5.16% of total variation (pseudo-F = 1.45, *p* = 0.140, *q* = 0.465). No organ colour retained a significant multivariate association after adjustment for zone and multiple testing (Fig. 5, S9 Table). In the multiple factor analysis, the first two dimensions accounted for 22.35% of total inertia. DPPH inhibition made the largest contribution to the first dimension (39.66%) and the phenolic acid indices to the second (48.15%). The largest RV coefficient between pigmentation and a chemical block was 0.208 for the mineral and protein block. None of the four block comparisons met the adjusted threshold (Fig. 6, S10 Table).

**Fig. 3.**
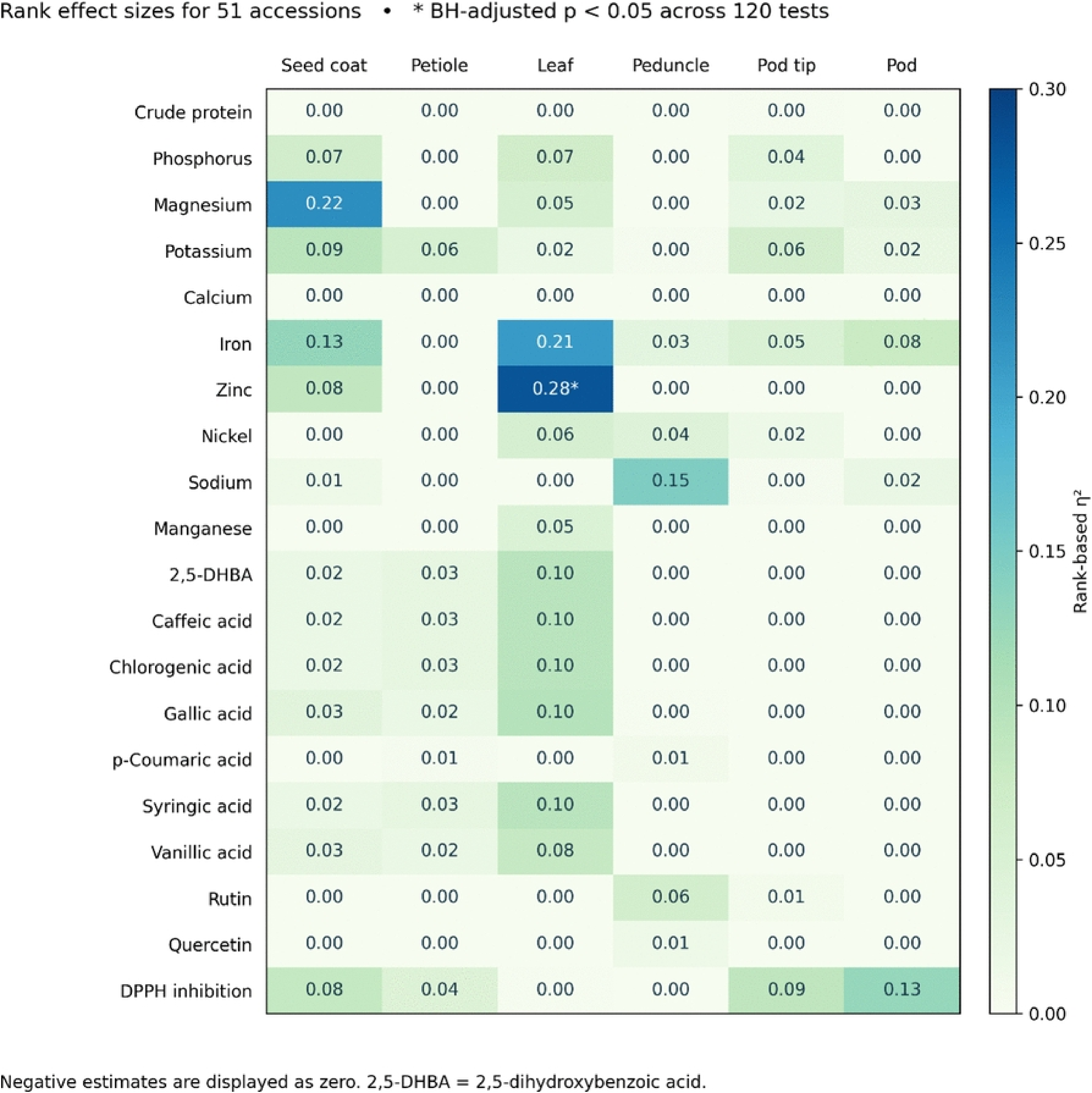
Associations between six organ pigmentation traits and 20 seed chemical traits in 51 cowpea accessions from Ghana. **Key.** Each cell shows the rank-based effect size (η²) for differences in a seed chemical trait among the colour categories of one organ. Darker blue indicates a larger effect. Negative estimates are displayed as zero.

**Fig. 4.**
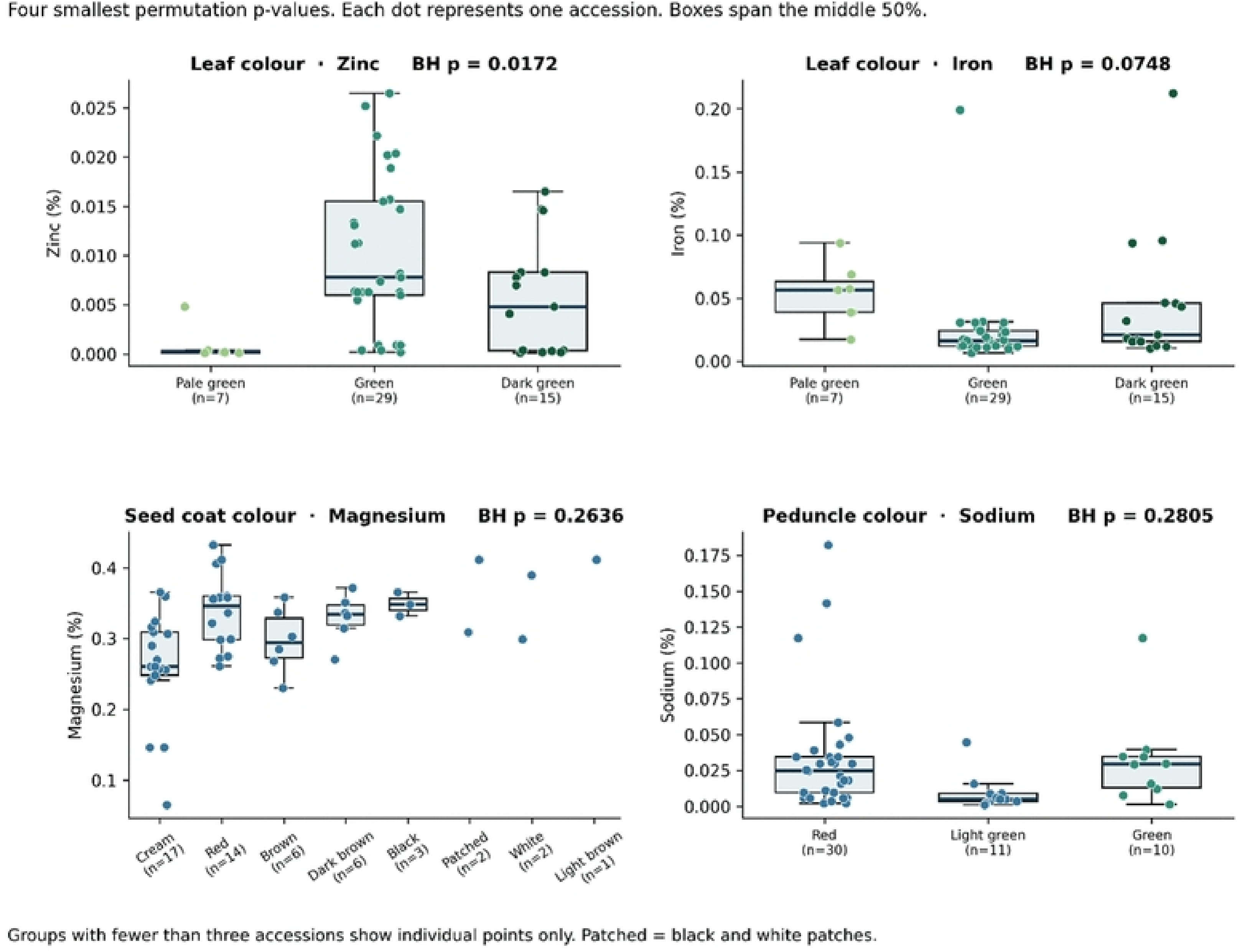
Seed zinc and iron concentrations by leaf colour, magnesium by seed coat colour, and sodium by peduncle colour in 51 cowpea accessions from Ghana. **Key.** Each dot represents one accession. Boxes span the middle 50% of values, and the horizontal line marks the median. The number below each colour category (n) gives its sample size. Categories with fewer than three accessions show individual points only. “Patched” denotes a black-and-white seed coat. The panels show the four comparisons with the smallest permutation p-values. Panel headings report Benjamini–Hochberg (BH) adjusted p-values across all 120 comparisons.

**Fig. 5.**
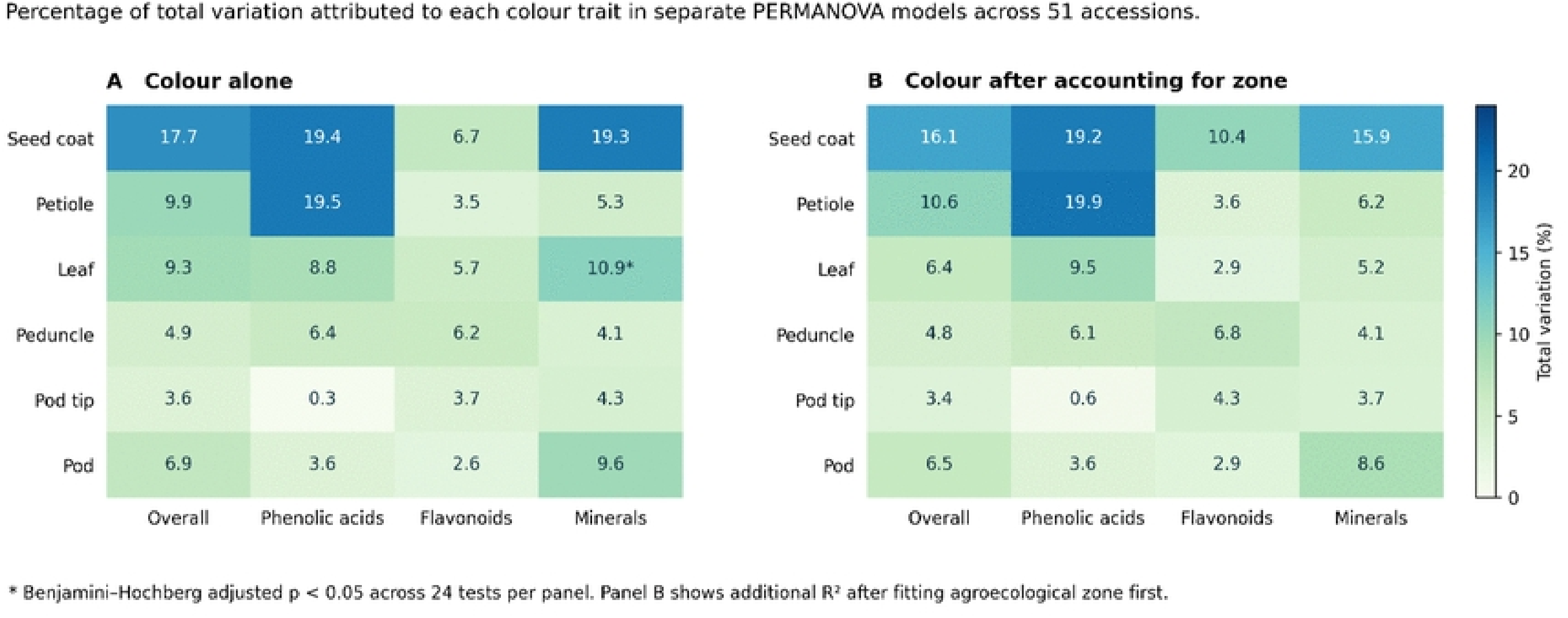
Variation in cowpea seed chemical profiles associated with organ colour before and after adjustment for agroecological zone. **Key.** Heatmap cells show the percentage of total chemical variation associated with each organ colour in separate permutational multivariate analyses of variance (PERMANOVA) across 51 cowpea accessions from Ghana. Columns represent the overall chemical profile and three trait groups: phenolic acids, flavonoids and minerals. Panel A shows the variation associated with colour alone. Panel B shows the additional variation associated with colour after fitting agroecological zone first. Darker blue indicates a larger percentage. An asterisk marks a Benjamini–Hochberg-adjusted p < 0.05 across the 24 tests in each panel.

**Fig. 6.**
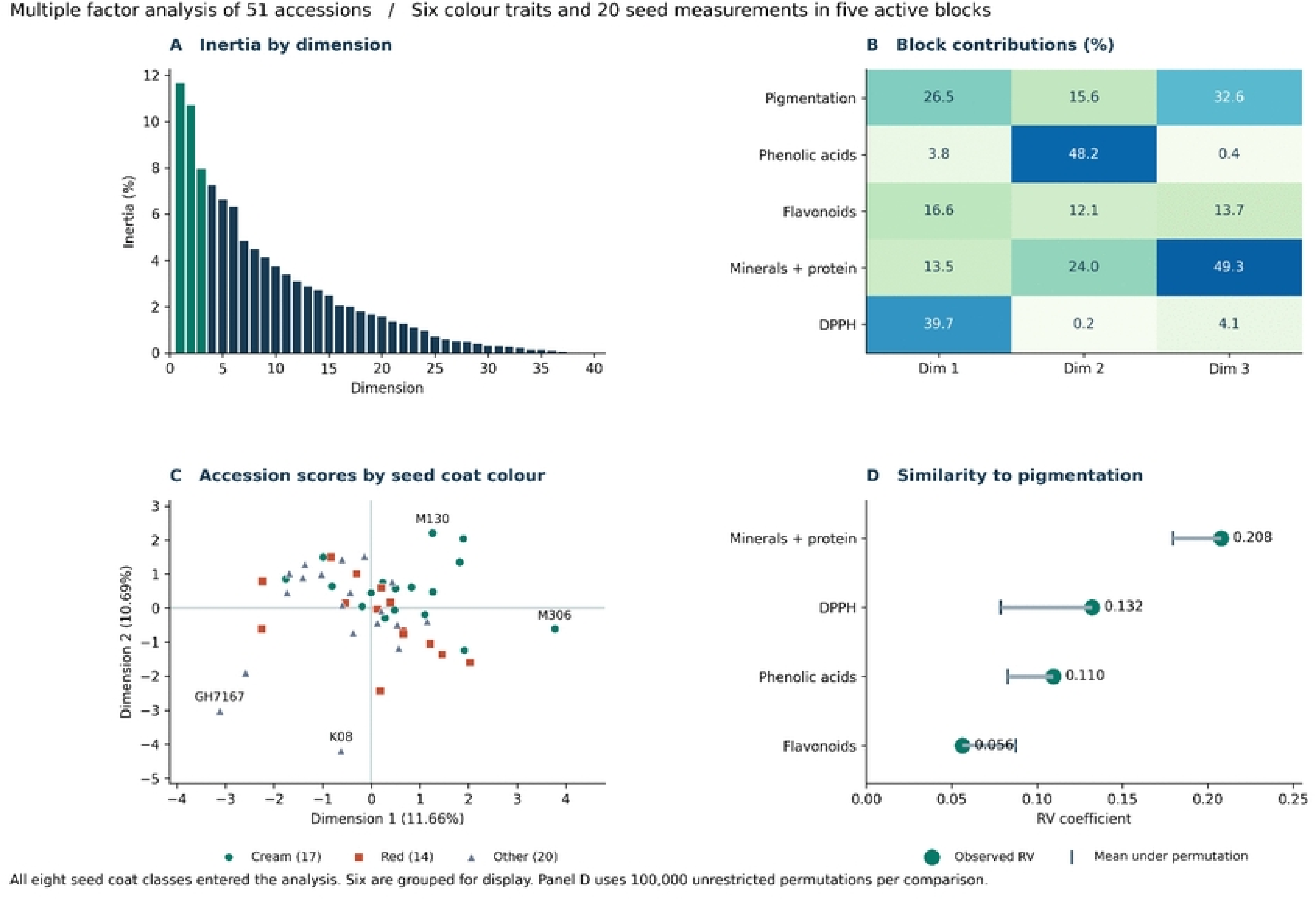
Multiple factor analysis of morphological pigmentation and seed chemistry in 51 cowpea accessions from Ghana. **Key.** Panel A shows the percentage of total variation (inertia) captured by each dimension. Panel B shows how much each of the five trait groups contributes to the first three dimensions. Panel C plots accession scores on the first two dimensions by seed coat colour. All eight colour categories entered the analysis; six are grouped as “Other” for display. Panel D compares the overall pigmentation profile with each chemical trait group using the RV coefficient. Dots show observed RV values, and vertical ticks show the mean from 100,000 permutations.

#### 3.2.2 Machine learning prediction of seed chemical composition using morphological pigmentation

Of the 20 chemical targets, only magnesium and potassium exceeded the permutation expectation in the primary ridge regression analysis after multiple-testing correction (*q* = 0.020 for each). Using all six organ colours reduced held-out mean squared error by 25.63% for magnesium and 16.08% for potassium relative to predicting the training-set mean. All five regression algorithms reduced magnesium prediction error. Support vector regression gave the largest observed reduction (31.97%) in the exploratory comparison (Fig. 7, S11 Table). Shuffling seed coat colour increased magnesium prediction error by 36.50%, and omitting it increased error by 25.67%. For peduncle colour, the increases were 25.30% and 4.02%, respectively. Petiole colour contributed most to potassium prediction accuracy by both measures. Shuffling it increased error by 9.87%, and omitting it increased error by 11.08%. Seed coat and petiole colours had similar mean absolute contributions to individual potassium predictions (Figs. 8 and 9, S12 Table).

**Fig. 7.**
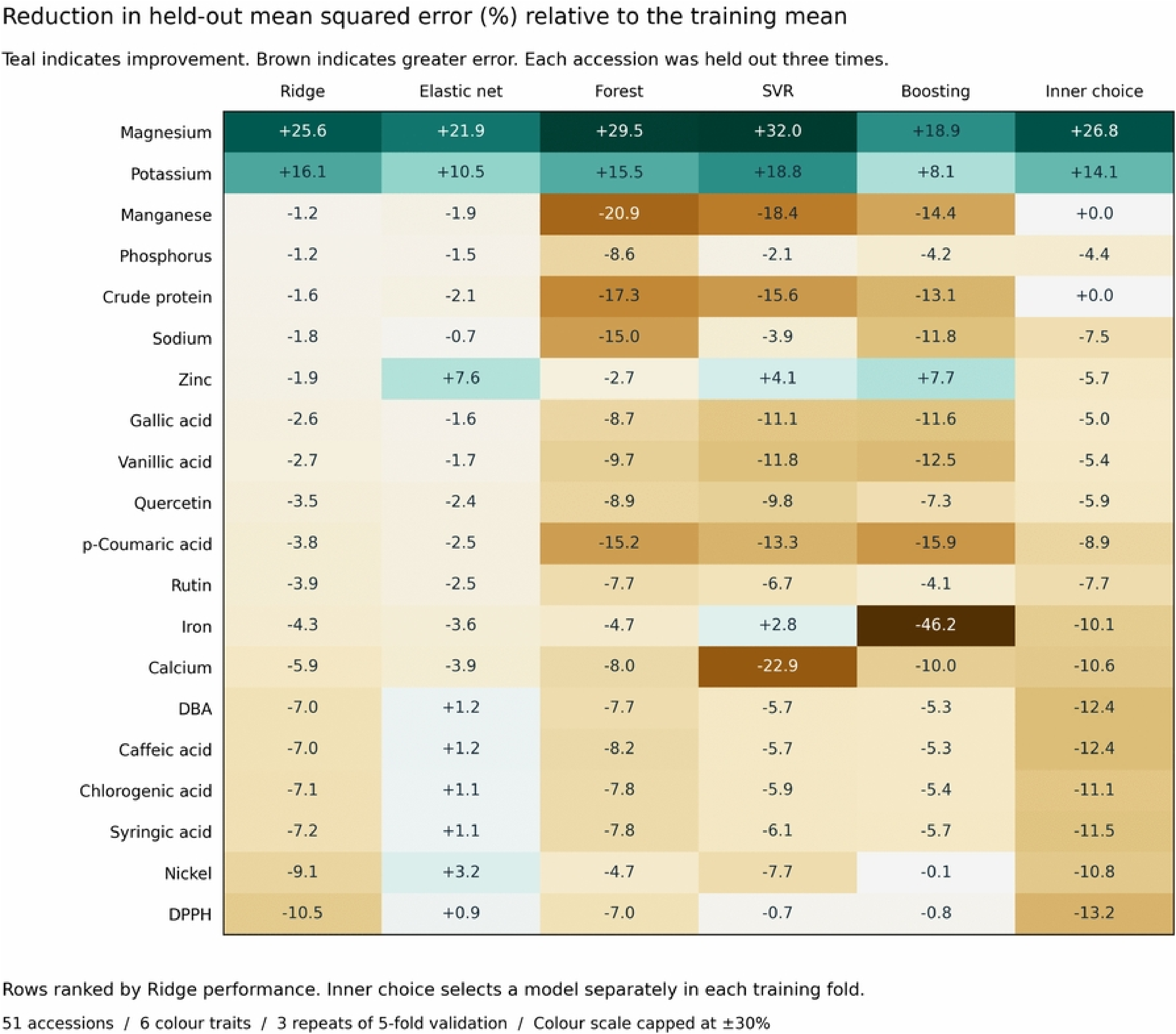
Cross-validated prediction of 20 seed chemical traits from six organ colour traits in 51 cowpea accessions from Ghana. **Key.** Each cell shows the percentage reduction in mean squared prediction error for held-out accessions relative to predicting the training-set mean. Teal indicates lower error, brown indicates higher error, and zero indicates equal performance. Five-fold cross-validation was repeated three times. “SVR” denotes support vector regression, and “Inner choice” shows the performance of selecting a model within each training fold. Rows are ordered by ridge regression performance. The colour scale is capped at ±30%, while cell labels give the actual values.

**Fig. 8.**
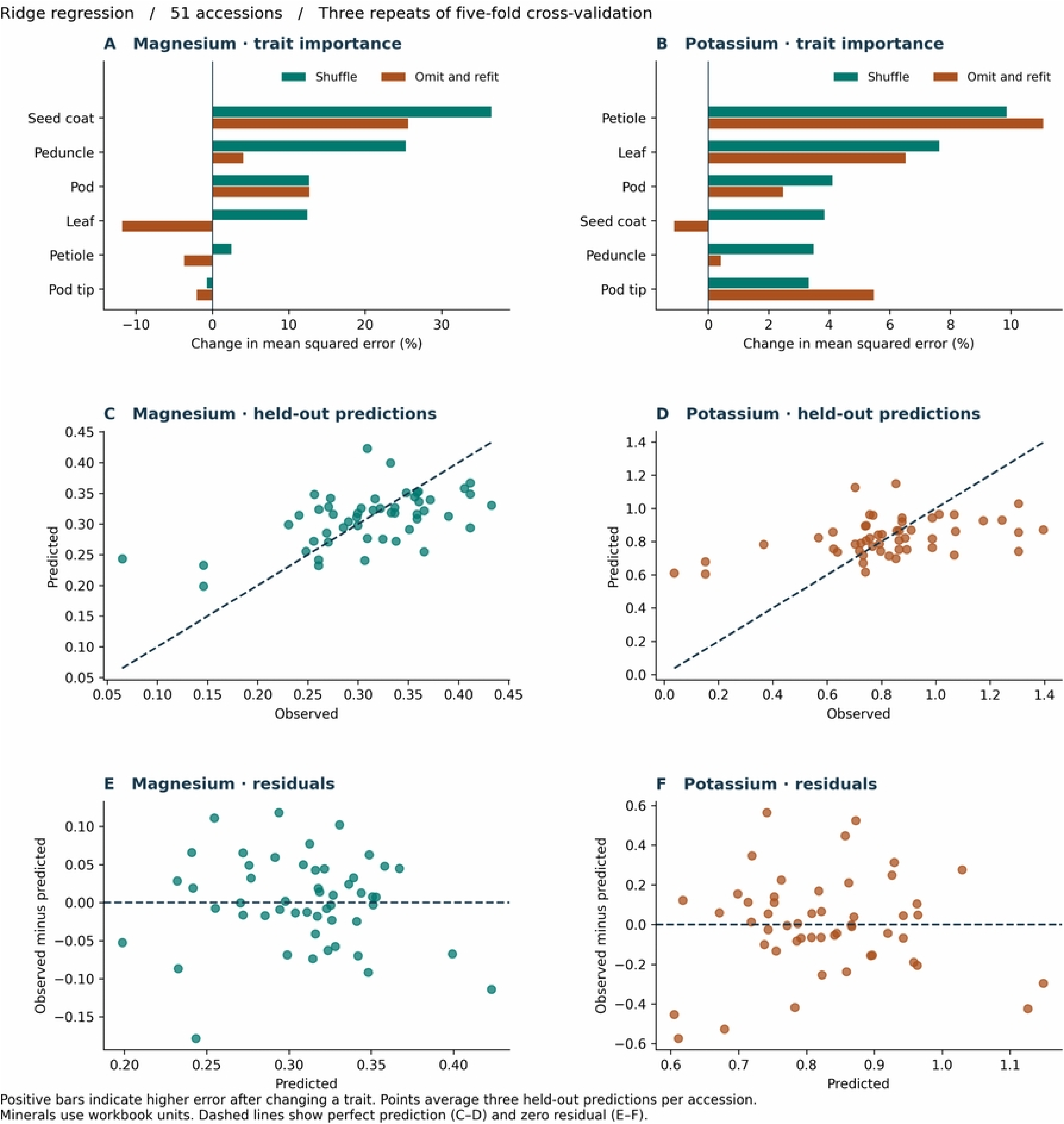
Importance of six organ colour traits for predicting seed magnesium and potassium concentrations in 51 Ghanaian cowpea accessions. **Key.** Panels A and B show the percentage change in held-out mean squared error when each colour trait was shuffled (teal) or omitted and the ridge regression model refitted (brown). Positive values indicate that disrupting or removing the trait increased prediction error. Panels C and D compare observed and predicted concentrations. Each point represents one accession, with predictions averaged across three repeats of five-fold cross-validation. The dashed diagonal marks perfect agreement. Panels E and F show residuals (observed minus predicted), with the dashed line marking zero error.

**Fig. 9.**
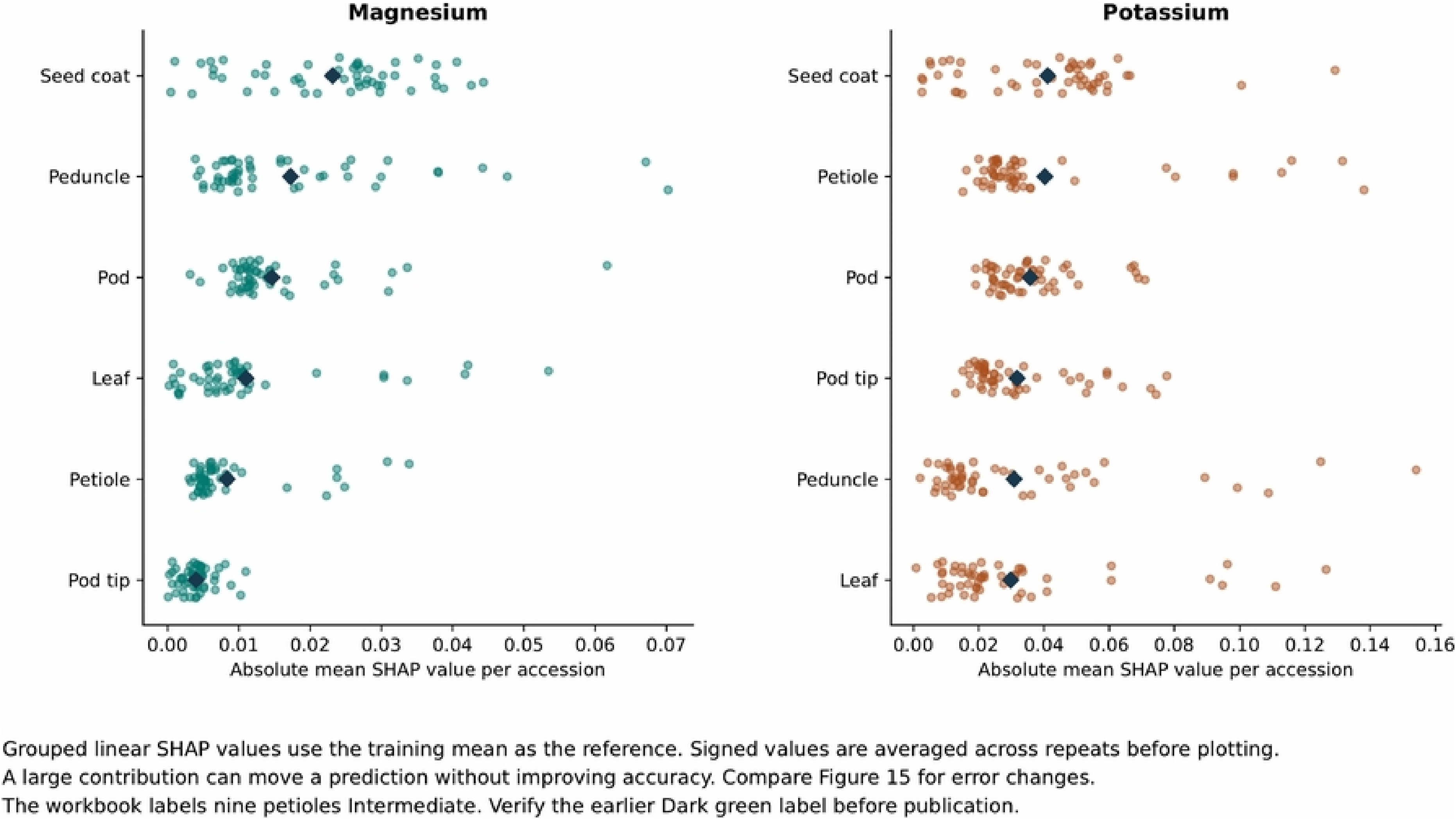
Accession-level contributions of organ colour to predicted seed magnesium and potassium concentrations in cowpea. **Key.** Each point represents the contribution of one organ’s colour to the prediction for one accession, estimated using grouped linear SHAP (Shapley additive explanations). Signed contributions were averaged across validation repeats before taking their absolute values. Points farther to the right indicate larger shifts from the model’s training-set reference in either direction. Black diamonds mark the average absolute contribution across accessions.

#### 3.2.3 Reverse prediction of morphological pigmentation using seed chemical composition

Leaf colour was the only organ trait for which the primary support vector machine exceeded the permutation expectation after adjustment (*p* = 0.001, *q* = 0.006). Balanced accuracy was 63.82% against a three-class baseline of 33.33%. Recall was 72.41% for green, 66.67% for dark green and 52.38% for pale green leaves. For pod colour, the model classified 91.7% of held-out observations from pale tan pods as straw (Figs. 10 and 11, S13 Table).

**Fig. 10.**
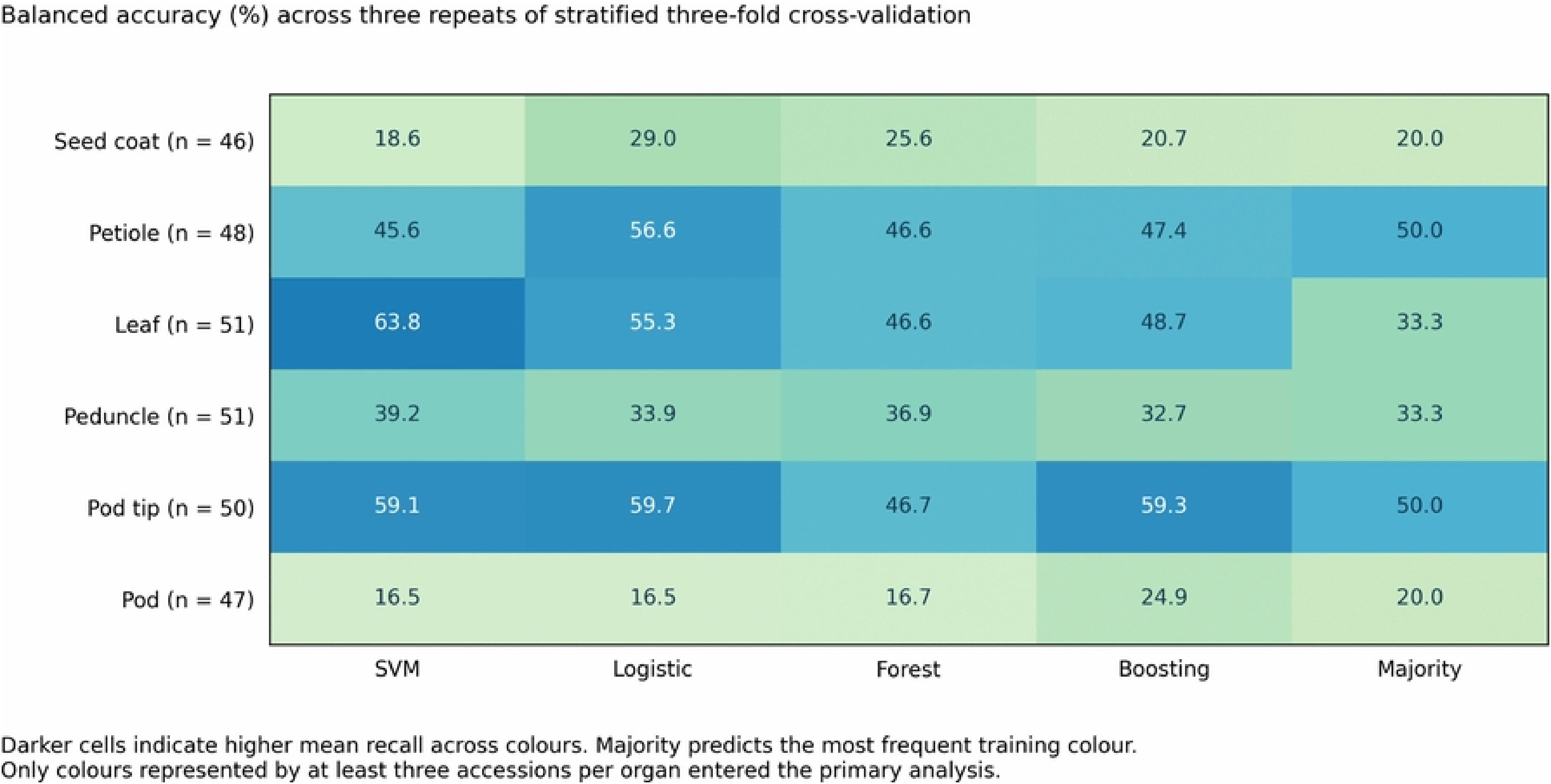
Prediction of six organ colour traits from 20 seed chemical measurements in Ghanaian cowpea accessions. **Key.** Rows represent organs and columns represent classification models. Each cell shows balanced accuracy (%) across three repeats of stratified three-fold cross-validation. Balanced accuracy gives equal weight to each colour class by averaging the percentage correctly classified within each class. Darker shading indicates higher accuracy. SVM denotes support vector machine. The majority baseline predicts the most frequent colour in the training data. The n beside each organ gives the number of accessions retained after excluding colour classes represented by fewer than three accessions.

**Fig. 11.**
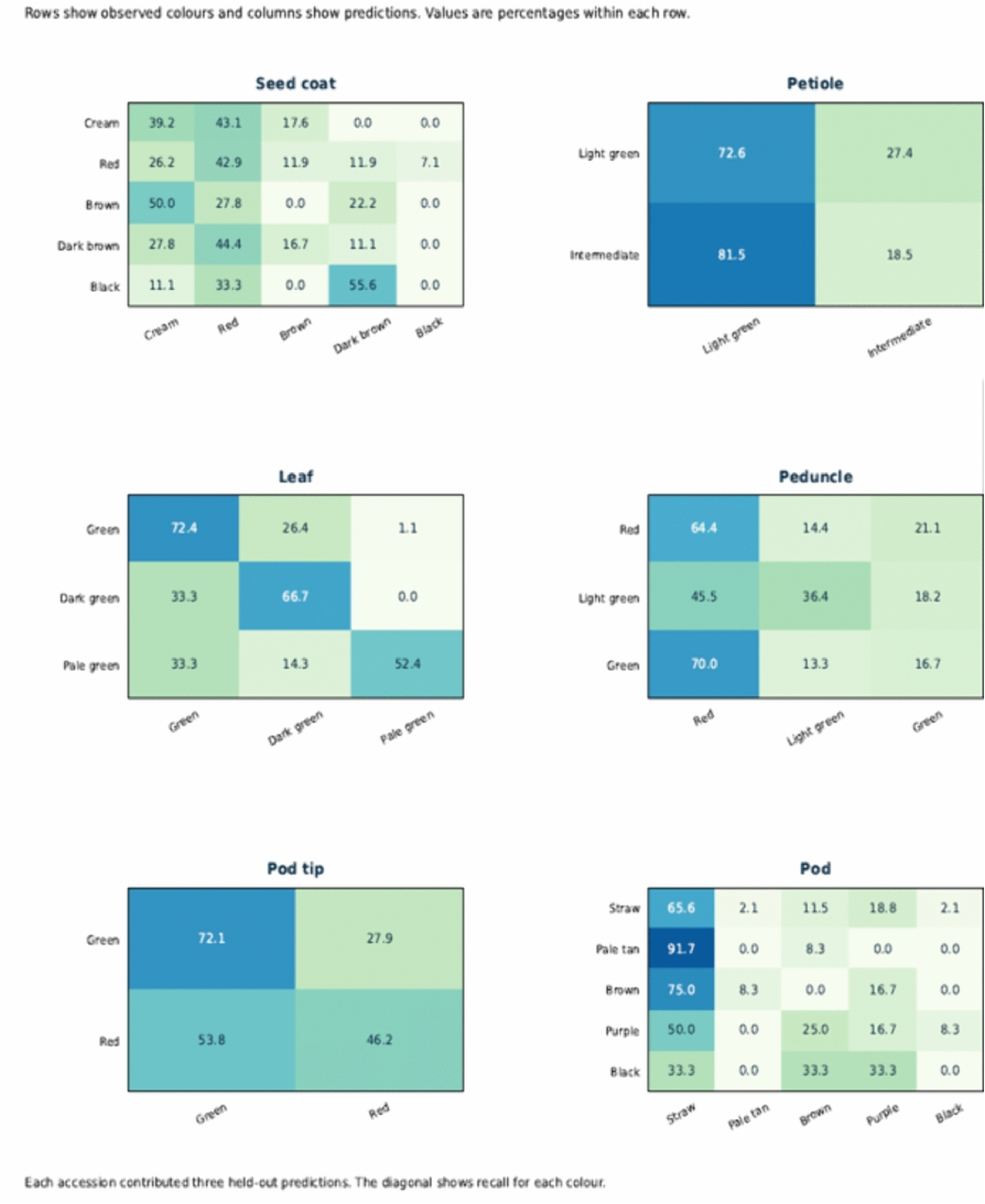
Observed and predicted colour classes for six cowpea organs classified from seed chemistry using a support vector machine. **Key.** Each panel shows one organ. Rows indicate observed colours and columns indicate predicted colours. Each accession contributed three held-out predictions. Values are percentages within each observed colour class. Diagonal cells show the percentage correctly classified (recall), and off-diagonal cells show which colours the model confused. Darker shading indicates a larger percentage.

Shuffling magnesium, potassium and zinc reduced balanced accuracy for leaf colour by 6.5, 6.0 and 5.3 percentage points, respectively, in the primary analysis. Across 50 validation partitions, zinc ranked first in 44% of partitions, and shuffling it reduced accuracy in every partition (Fig. 12, S13 and S15 Tables). Leaf colour alone reduced prediction error by 9.81% for magnesium and 2.51% for potassium. In the reverse analysis, magnesium and potassium together classified leaf colour with 33.5% balanced accuracy. Balanced accuracy was 57.1% using the nine minerals, 40.3% using the nine phenolic indices and 63.8% using all 20 measurements (Fig. 13, S14 Table).

**Fig. 12.**
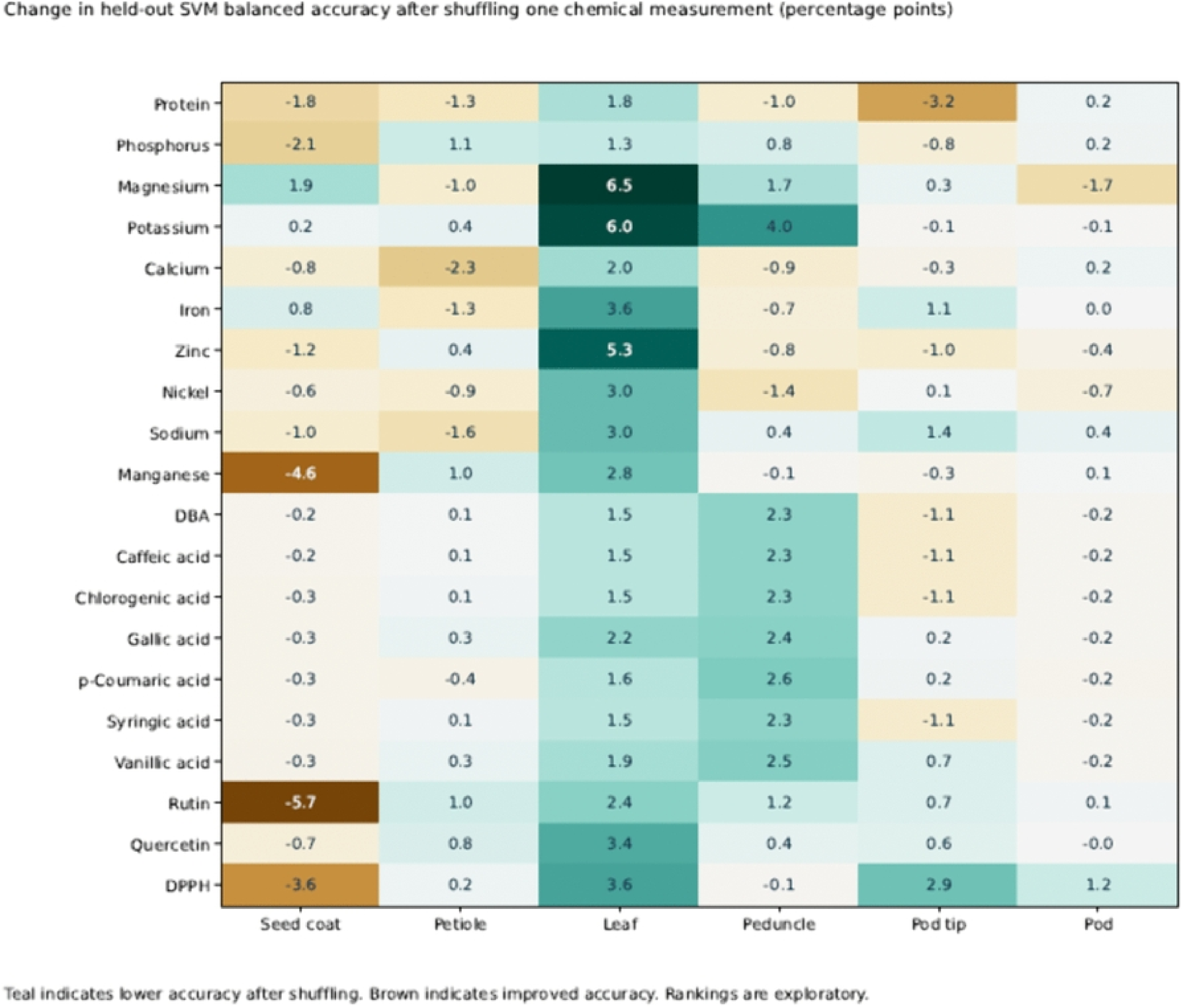
Importance of individual seed chemical measurements for predicting cowpea organ colour with a support vector machine. **Key.** Rows represent seed chemical measurements and columns represent organs. Each value is the decrease in held-out balanced accuracy, in percentage points, after shuffling one chemical measurement. Positive values (teal) indicate that shuffling reduced accuracy. Negative values (brown) indicate that accuracy improved after shuffling. Values near zero indicate little change.

**Fig. 13.**
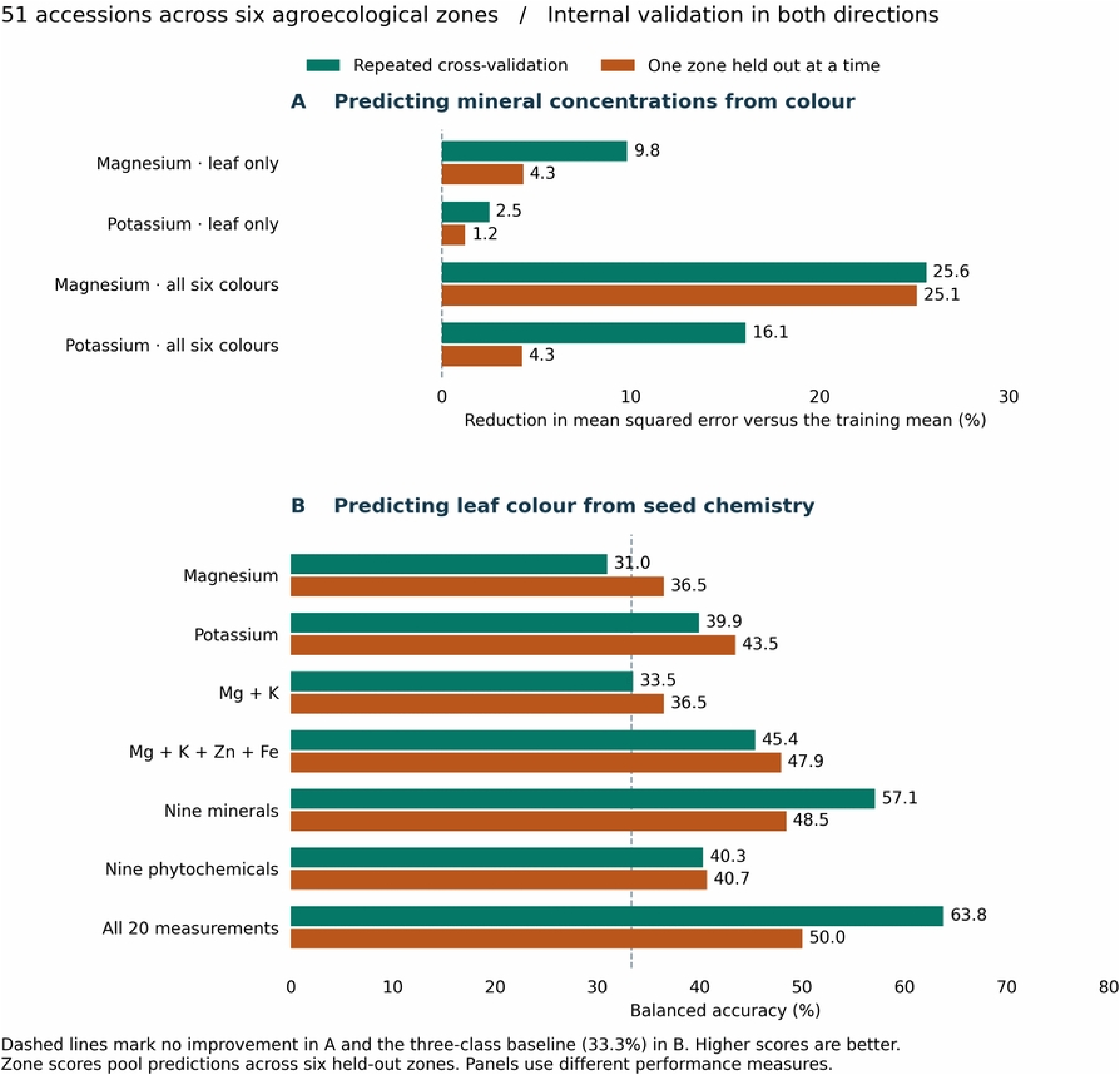
Prediction of seed magnesium and potassium from organ colour and of leaf colour from seed chemistry in 51 Ghanaian cowpea accessions. **Key.** Panel A shows the percentage reduction in mean squared error relative to predicting the training-set mean. Models used either leaf colour alone or all six organ colours. Panel B shows balanced accuracy for classifying three leaf colours from different sets of seed chemical measurements. Teal bars show repeated cross-validation. Brown bars pool predictions from six tests, each holding out one agroecological zone. Dashed lines mark zero error reduction in A and the three-class baseline of 33.3% in B.

### 3.3. Third step: Testing for stability, origin and selection

#### 3.3.1 Sensitivity to sample size and individual accessions

Across 50 validation partitions, the six-colour model reduced magnesium prediction error by 29.40% (conditional 95% bootstrap interval −5.20% to 46.47%) and potassium prediction error by 14.50% (−17.01% to 30.81%). M231 had the greatest influence on both mineral predictions in the accession-deletion analysis. Seed coat colour ranked first for magnesium in 88% of partitions. For leaf colour, balanced accuracy was 59.10% with all 20 predictors (conditional 95% bootstrap interval 46.79–71.04%) and 59.81% after removing three redundant acid indices. The paired comparison of the mineral and phenolic panels gave a corrected *p* = 0.489. Increasing the training set from 12 to 34 accessions improved magnesium prediction and leaf classification with the full chemical panel (Fig. 14, S15 Table).

**Fig. 14.**
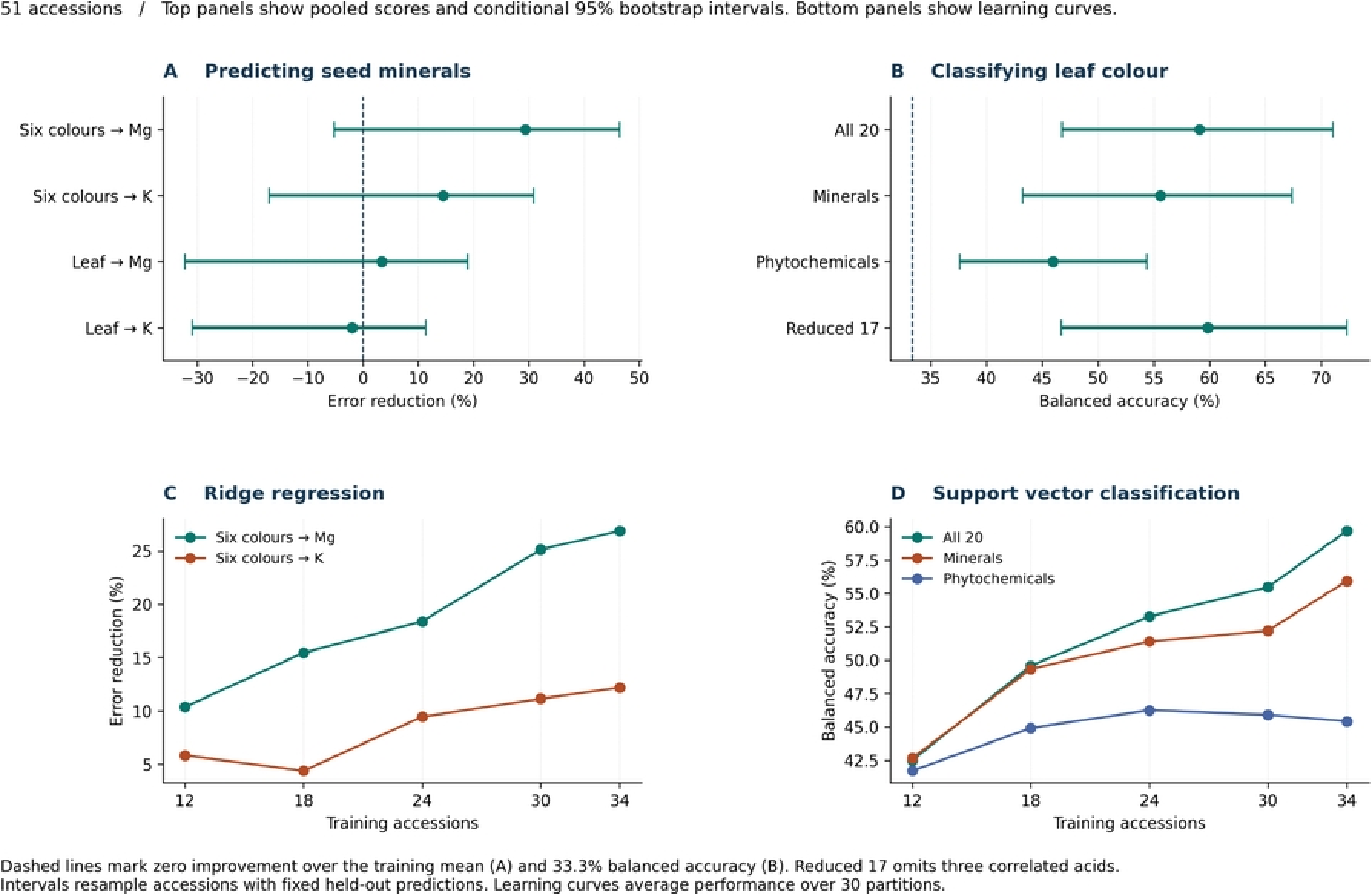
Uncertainty and training-sample effects in the prediction of seed mineral concentrations and leaf colour in cowpea. **Key.** Points in panels A and B show pooled prediction scores. Horizontal bars show conditional 95% bootstrap intervals obtained by resampling accessions while keeping their held-out predictions fixed. Dashed lines mark zero error reduction in A and 33.3% balanced accuracy in B. Panels C and D show mean performance over 30 partitions as training size increased from 12 to 34 accessions. The reduced 17-trait panel omits three correlated phenolic acids.

#### 3.3.2 Identification and selection of promising cowpea accessions based on integrated nutritional and phytochemical profiles

With equal weights for crude protein, minerals, phenolic indices and DPPH inhibition, M631 ranked first (71.43), followed by M341 (71.30), M651 (69.43), GH7220 (67.75) and M349 (66.99). M631 scored higher than M341 for DPPH inhibition, while M341 scored higher for the phenolic indices. M349 had the highest crude protein content (31.09%). M3A ranked first when the score included only protein and minerals. M231, M723 and M130 shared cream seed coats, pale green leaves, green pod tips and straw pods. The recorded magnesium concentration of M723 was approximately 5.6 times that of M130 (Figs. 15 and 16, S16 Table).

**Fig. 15.**
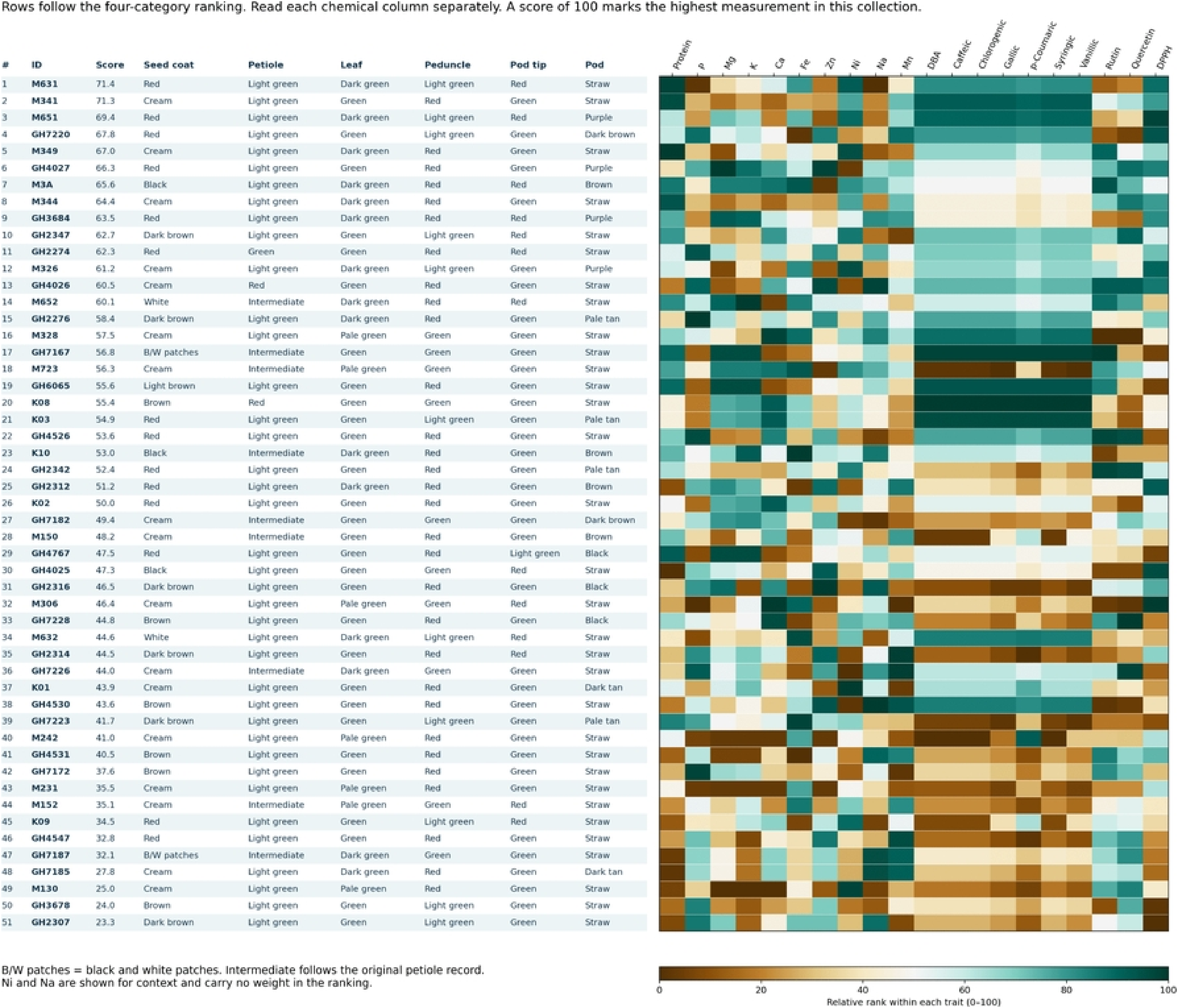
Organ pigmentation and relative seed chemical profiles of 51 Ghanaian cowpea accessions ranked by a four-category score. **Key.** Each row represents one accession. The left panel gives its overall rank, score and six organ colours. The heatmap shows its relative standing for each of 20 seed chemical traits, from brown (lowest) to dark teal (highest). Read each column separately. The overall score weights protein, minerals, phenolics and DPPH inhibition equally. Nickel and sodium are displayed for context and carry no weight in the score.

**Fig. 16.**
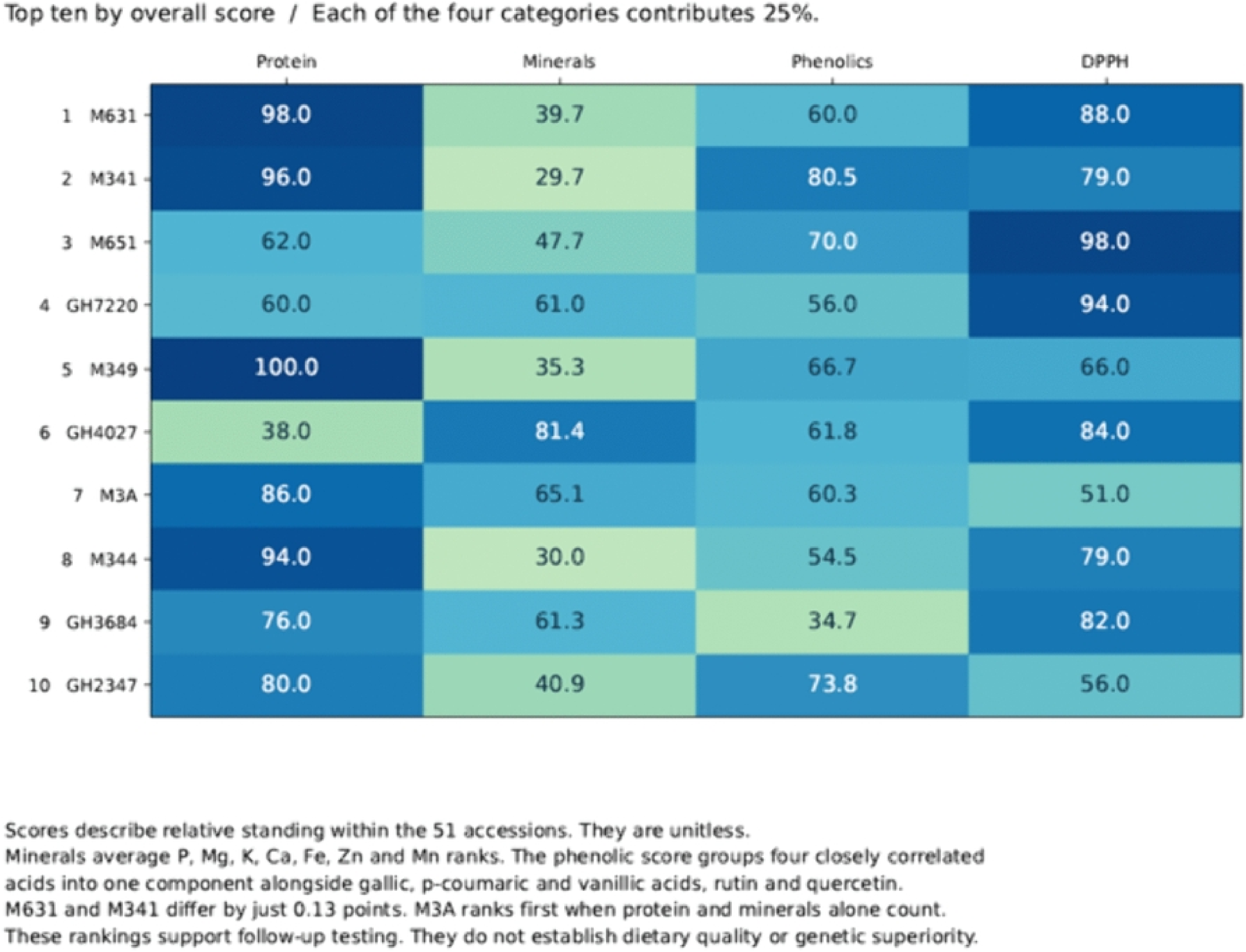
Contributions of protein, minerals, phenolics and DPPH inhibition to the scores of the ten highest-ranked cowpea accessions. **Key.** Rows follow overall rank. Cells show unitless category scores calculated relative to the 51 accessions, with each category contributing 25% of the overall score. The mineral score averages seven mineral ranks. The phenolic score groups four closely correlated acids into one component to limit their combined influence.

All four purple-podded accessions ranked among the top ten for DPPH inhibition, compared with six of the other 47 (Fisher’s exact *p* = 0.00084). This was the smallest unadjusted p-value among 140 enrichment tests (*q* = 0.118). Only one purple-podded accession ranked among the top five. Five of 14 red-seeded accessions ranked in the overall top ten, compared with five of 37 accessions with other seed coat colours (*p* = 0.113). No colour group met the 5% false discovery threshold (Figs. 17 and 18, accession rankings in S16 Table).

**Fig. 17.**
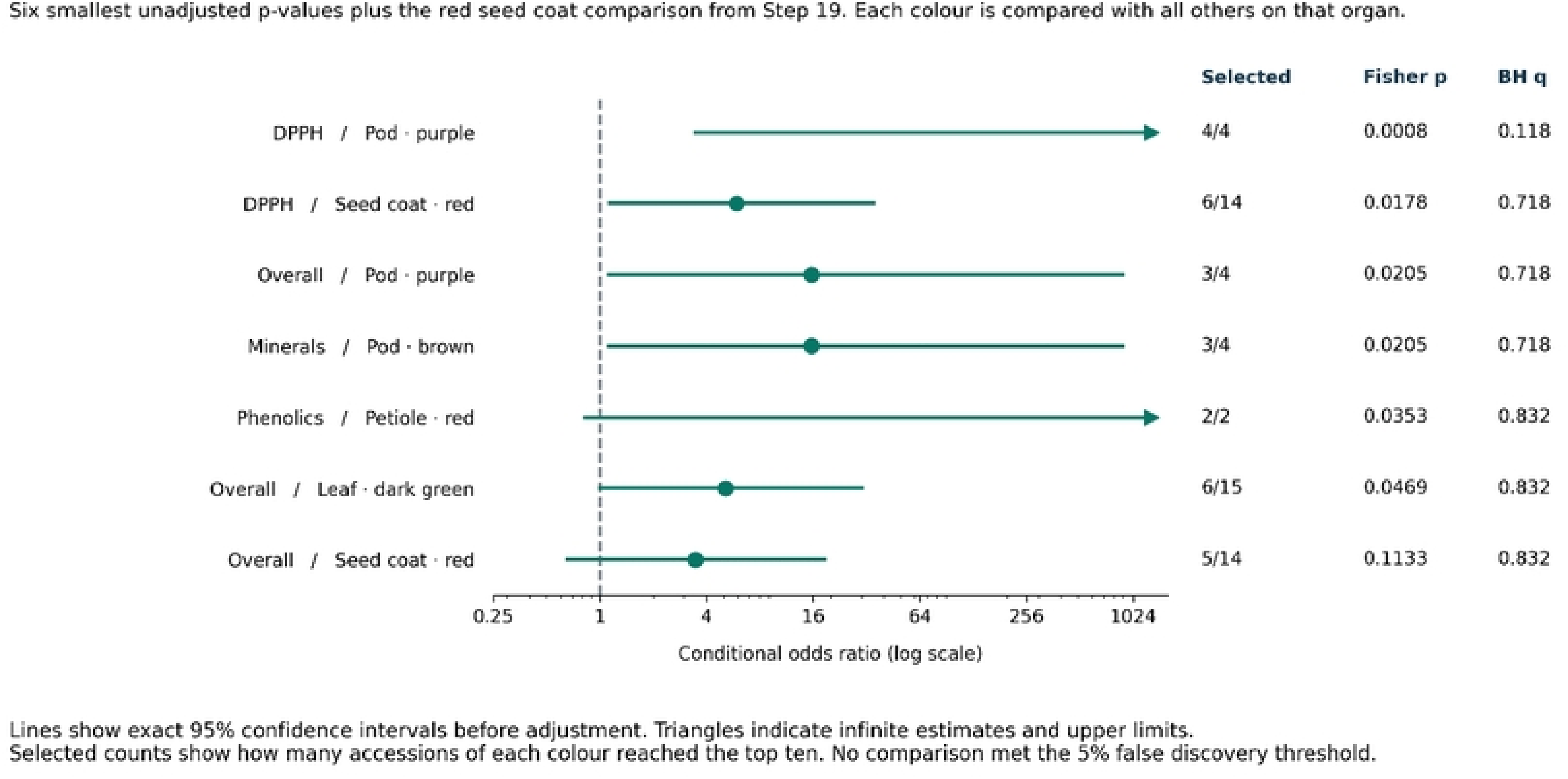
Associations between organ colour and the odds of ranking among the top ten cowpea accessions. **Key.** Each row compares accessions of one colour with all other accessions for that organ. The plot shows the six comparisons with the smallest unadjusted p-values and the red seed coat comparison for overall rank. Points indicate conditional odds ratios, horizontal lines show exact 95% confidence intervals, and the dashed line marks equal odds. Triangles indicate infinite estimates and upper limits. The fractions give the number reaching the top ten out of the number with that colour. Fisher’s exact p-values and Benjamini–Hochberg adjusted q-values are shown alongside.

**Fig. 18.**
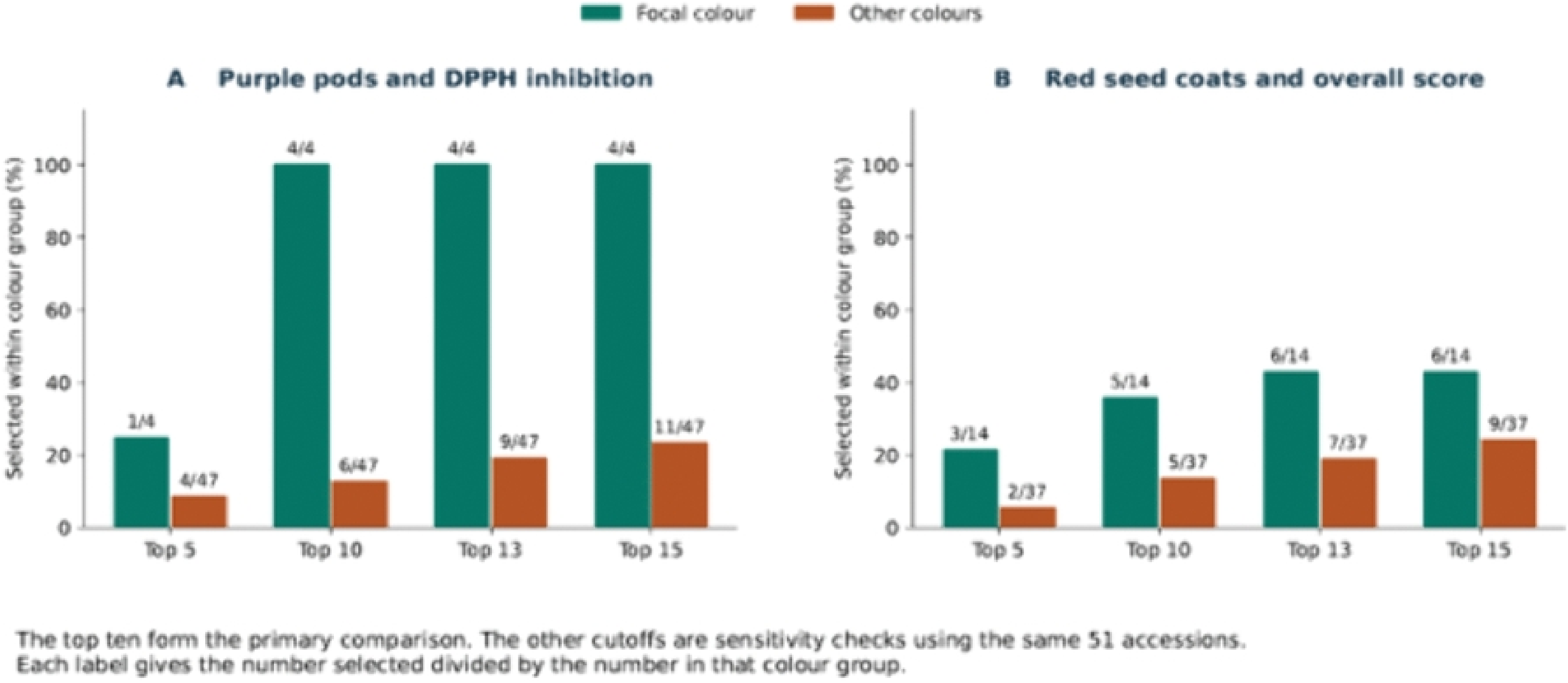
Sensitivity of colour enrichment to the number of cowpea accessions selected. **Key.** Panel A compares purple pods with other pod colours for DPPH inhibition. Panel B compares red seed coats with other seed coat colours for overall score. Bars show the percentage of each colour group selected at cutoffs of 5, 10, 13 and 15 accessions. Fractions above the bars give the selected count and group size. The top ten was the primary cutoff.

The four purple-podded accessions originated from two zones. Conditional on zone, 1.29 were expected in the DPPH top ten and four were observed (exact *p* = 0.007, *q* = 0.741). On the continuous DPPH scale, purple-podded accessions averaged 10.05 percentage points higher inhibition after adjustment for zone (*p* = 0.088).

#### 3.3.3 Relative contributions of morphological pigmentation and agroecological origin to seed chemical composition

For magnesium, zone alone, colour alone and both together reduced held-out error by 13.6%, 25.6% and 29.8%, respectively, relative to the training-set mean. For potassium, the corresponding reductions were −1.9%, 16.1% and 10.5%. Relative to the error of the zone-only model, adding colour reduced the remaining error by 18.74% for magnesium (within-zone permutation *q* = 0.010) and 12.20% for potassium (*q* = 0.012). For potassium, adding zone to the colour model increased in-sample adjusted *R*² from 43.4% to 57.9%, while the reduction in held-out error fell from 16.1% to 10.5% (Fig. 19).

**Fig. 19.**
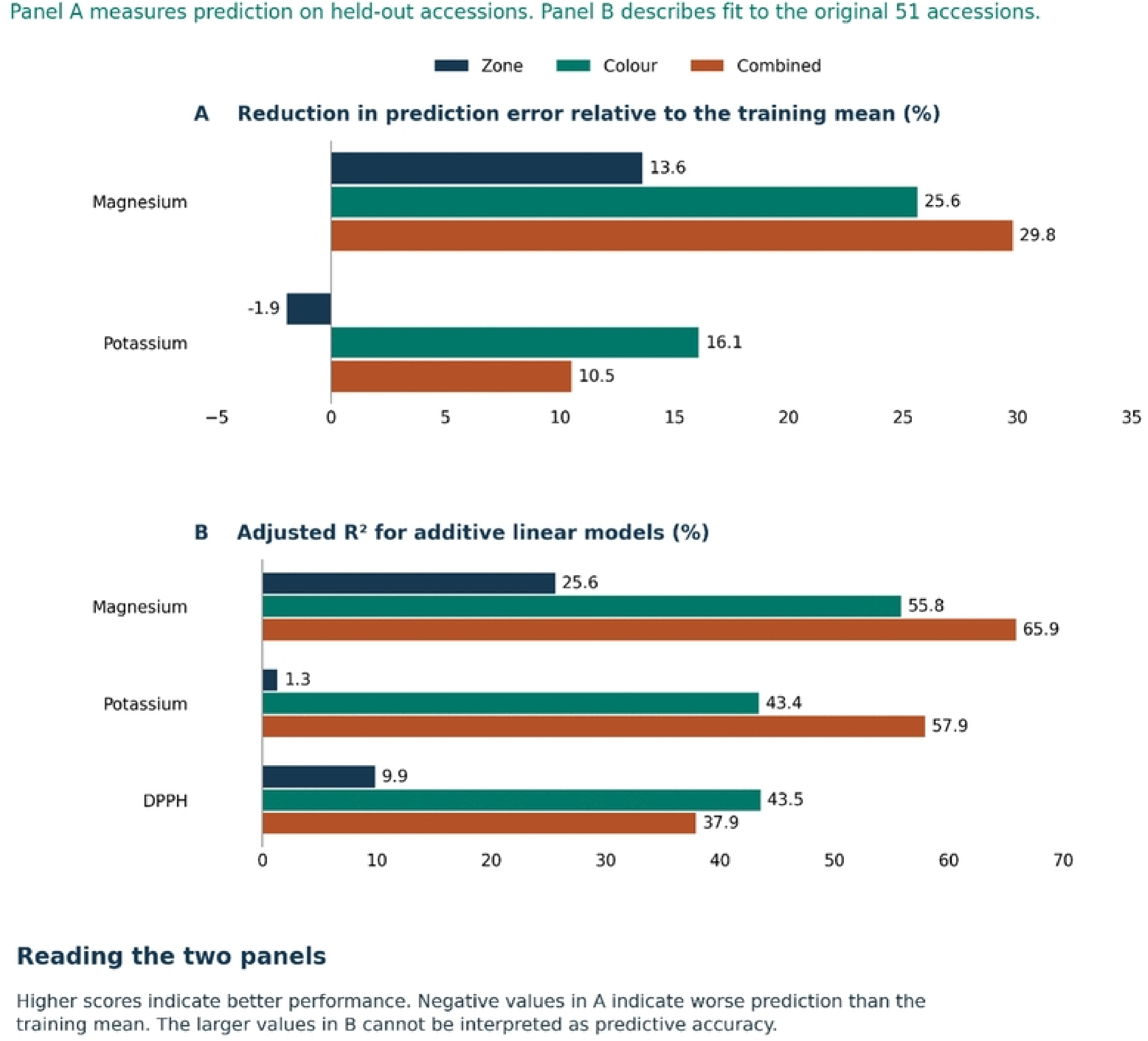
Contributions of organ colour and agroecological zone to seed mineral prediction and chemical variation in cowpea. **Key.** Navy, teal and brown bars represent models using zone alone, organ colour alone, and both together. Panel A shows the reduction in held-out prediction error relative to the training-set mean. Negative values indicate greater error than the baseline. Panel B shows adjusted R² for additive linear models fitted to all 51 accessions.

When each of the six zones was held out in turn, the six-colour model reduced prediction error by 25.14% for magnesium and 4.26% for potassium. For leaf colour, balanced accuracy fell from 63.8% in repeated validation to 50.0% in held-out zones with all 20 measurements, and from 57.1% to 48.5% with the mineral panel (Fig. 13, S14 Table). After chemical profiles were shuffled within zones, mean balanced accuracy was 34.9% for the full panel and 38.5% for minerals. Both observed scores exceeded their respective permutation expectations (*q* = 0.003 and 0.021). The phenolic panel achieved 40.3% against a permutation mean of 30.7% (*q* = 0.092) (Fig. 20).

**Fig. 20.**
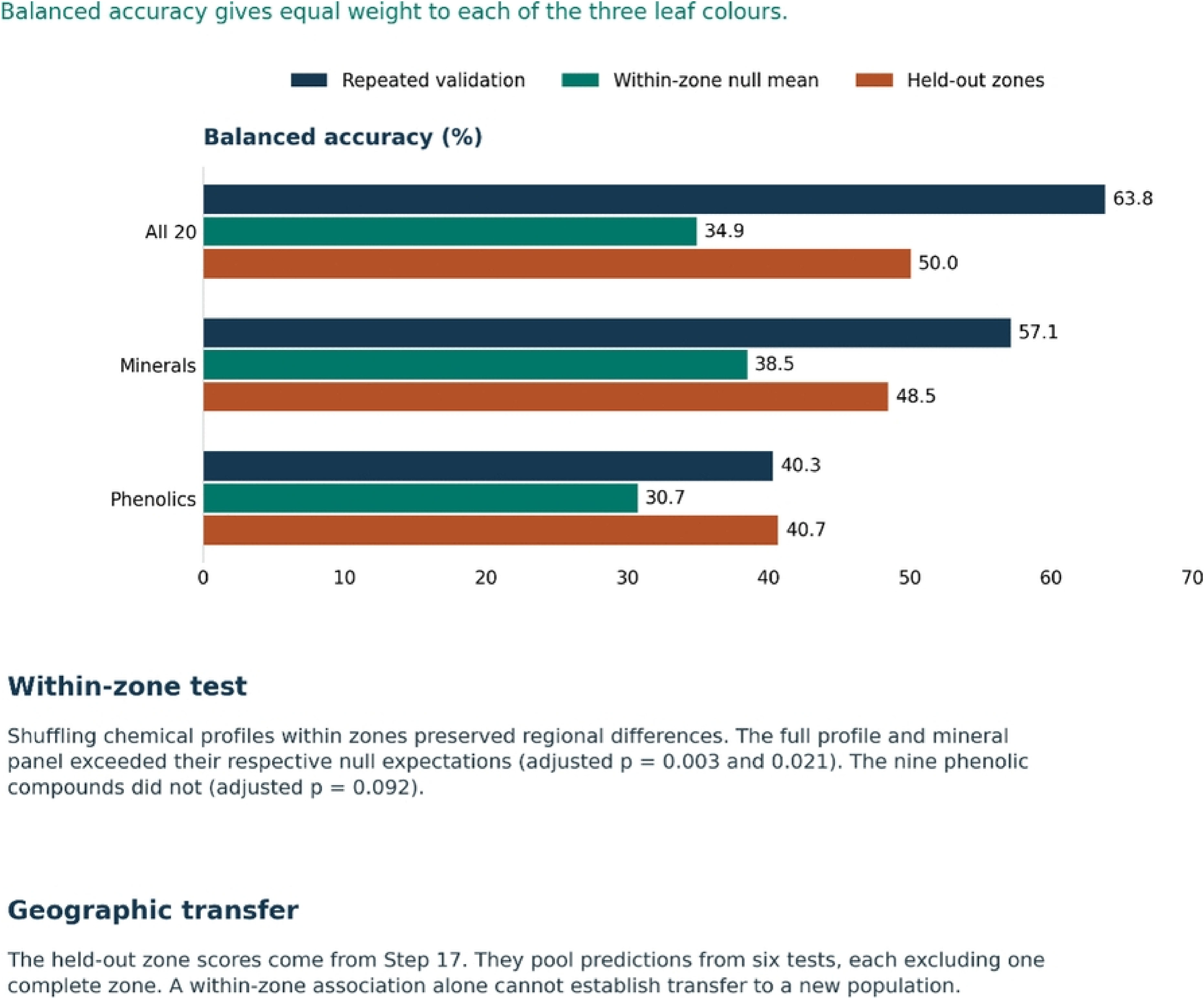
Prediction of cowpea leaf colour from seed chemistry within and across six agroecological zones. **Key.** Bars show balanced accuracy, giving equal weight to green, dark green and pale green leaves. Navy shows repeated cross-validation. Teal shows mean accuracy after chemical profiles were shuffled among accessions within each zone, preserving regional differences. Brown shows pooled accuracy when each zone was held out in turn. The three predictor sets comprise all 20 chemical measurements, nine minerals and nine phenolic assay indices.

## 4. Discussion

### 4.1 Diversity of pigmentation and seed chemistry

#### 4.1.1 Organ pigmentation

Seed coat colour alone captured only part of the visible diversity. Cream and red were the most frequent seed coats in this collection, whereas cream and white were common in an earlier collection grown in northern Ghana [5]. Accessions that shared a seed coat colour often differed in the colours of other organs. The eight seed coat categories expanded to 44 colour combinations when the other five organs were included. For germplasm screening, this means that choosing one representative of each seed coat colour would discard much of the visible variation in this collection.

Only petiole and peduncle colour remained associated after adjustment (S3 Fig). In a mapping panel of 296 cowpea varieties, Xiong et al. identified multiple genetic markers associated with seed coat colours and patterns [26]. Herniter et al. also found evidence of shared genetic control of black seed coats and purple pod tips [10]. The latter comparison illustrates why associations can depend on the material sampled. Our collection contained only three black-seeded accessions and no purple pod tips, so it could not directly test that particular relationship. The petiole–peduncle association warrants testing in a segregating population.

#### 4.1.2 Seed chemical variation and clustering

The lower end of the crude protein distribution merits particular scrutiny. Boukar et al. reported 17.5–32.5% crude protein across 1,541 cowpea lines [2]. The upper value in the present collection was similar, whereas the observed minimum of 5.25% was substantially lower. Chen et al. found a narrower range of 21.8–28.9% among 161 cowpea accessions [27]. Differences in germplasm and growing conditions complicate comparisons across studies. Checking the nitrogen calculations and reassaying independent seed samples from the lowest-protein accessions would help establish whether this difference is reproducible.

The tissue sampled and the analytical method help explain why seed coat colours overlapped in the chemical ordination. Ojwang et al. detected anthocyanins only in black and green seeds among the six colour phenotypes they examined [11]. Their separate analysis of proanthocyanidins identified catechin-7-O-glucoside as the predominant monomer [12]. In isolated seed coats from Ghanaian cowpea, Tsamo et al. found that delphinidin, catechin and related compounds helped distinguish accessions by pigmentation [7]. Krylova et al. also reported the highest anthocyanin concentrations in black-seeded cowpea [4]. Gutiérrez-Uribe et al. found approximately ten times as much flavonoid material in cowpea seed coats as in whole seeds [28]. Grinding the entire seed can therefore dilute a strong tissue-specific difference. Our panel included whole-seed protein, minerals and phenolic assay indices. It did not include a direct anthocyanin measurement. An association confined to a seed coat pigment could therefore be difficult to detect in this broader panel.

The seven phenolic acid indices contributed 87.57% of the first principal component (S8 Fig). All seven came from a shared Folin–Ciocalteu absorbance response expressed against different standards, and four produced identical accession rankings. The reagent responds to several classes of reducing substances [29]. Aluminium chloride assays likewise vary in their response to different flavonoid structures [30]. The indices therefore describe assay responses in standard equivalents. Establishing whether individual compounds accumulate together would require compound-specific measurements. Moreover, applying different increasing linear calibrations to exactly the same readings should preserve their rank order. The fact that only four indices ranked all accessions identically warrants checking the original absorbances, rounding and dilution calculations.

Removing three redundant indices left the cluster assignments unchanged (Fig. 2). This supports the reproducibility of the grouping under that particular change in weighting, although the remaining indices still share an assay response. GH6065, GH7167, K03 and K08 had higher mean acid-equivalent responses as a group but lower mean DPPH inhibition than the other 47 accessions. Their four distinct seed coat colours make them useful candidates for paired analyses of seed coats and cotyledons. Restricting chemical screening to a single colour could exclude accessions of interest.

### 4.2 Associations and prediction in both directions

#### 4.2.1 Associations between organ colour and seed composition

Leaf colour and seed zinc were the only pair among 120 comparisons to meet the adjusted threshold (*q* = 0.017). Pale green accessions had lower mean seed zinc than either green or dark green accessions. The association persisted when comparisons were restricted within zones (*p* = 0.002). By contrast, the fraction of mineral profile variation attributed to leaf colour fell from 10.9% to 5.16% when zone entered the model first (Fig. 5). A difference in one mineral can remain detectable even when the other minerals vary widely within each leaf colour group. The lack of a significant association between the combined pigmentation profile and any chemical block further limits the use of colour as a general indicator of composition.

Work in Ghana illustrates why pale leaves alone cannot diagnose a zinc deficiency. Among 27 cowpea genotypes grown in the Upper West Region, Belane and Dakora reported high grain zinc in Vuli-1 despite relatively low leaf zinc [31]. In a two-season study, Oliveira et al. increased grain zinc in all 20 cowpea genotypes tested by applying zinc to the foliage [32]. Together, these findings suggest that zinc supply and its distribution between tissues deserve separate attention. Measuring leaf zinc and chlorophyll at a common growth stage, followed by seed zinc at harvest on the same plants, would extend earlier comparisons of cowpea leaves and seeds [31, 33]. The seven pale green accessions provide a starting point for this test.

#### 4.2.2 Prediction of seed chemistry from organ colour

Magnesium and potassium were the only two of 20 targets for which colour improved prediction beyond the permutation expectation after adjustment (*q* = 0.020 for each). Combining the six colours reduced mean squared error by 25.6% for magnesium and 16.1% for potassium, compared with 9.8% and 2.5% using leaf colour alone (Figs. 7 and 13). This helps explain why the clearest individual association involved zinc while the strongest predictive result involved magnesium. The first analysis compared groups defined by one organ, whereas the second tested whether several organs jointly predicted a continuous measurement in unseen accessions.

Seed coat colour contributed most to magnesium prediction, and petiole colour contributed most to potassium prediction accuracy. Shuffling peduncle colour increased magnesium prediction error by 25.3%, but omitting the peduncle and refitting the model increased it by only 4.0%. The fitted model relied on peduncle colour, yet other traits could recover much of that information after refitting. This interpretation is consistent with the observed petiole–peduncle association and with evidence that correlated predictors complicate permutation importance [34]. Similarly, seed coat and petiole colour shifted individual potassium predictions by comparable amounts even though petiole colour contributed more to overall accuracy (Figs. 8 and 9). SHAP values describe contributions to a fitted prediction [23]. The genetic basis of these mineral associations remains unresolved.

#### 4.2.3 Prediction of organ colour from seed chemistry

Leaf colour was the only organ colour that seed chemistry classified above the adjusted permutation threshold (*q* = 0.006). Balanced accuracy reached 63.8% against a three-class baseline of 33.3%, but the classifier recognised only 52.4% of pale green leaves (Figs. 10 and 11). Thus, the leaf group with the lowest mean seed zinc was also the hardest to identify. Its small size and the overlap in individual chemical profiles limit the usefulness of a group mean for classifying an unfamiliar accession.

Magnesium and potassium together classified leaf colour at 33.5% balanced accuracy, close to the three-class baseline. The nine minerals together achieved 57.1% balanced accuracy, and shuffling zinc reduced leaf-colour accuracy in all 50 partitions. This agrees with the leaf–zinc comparison, although correlations among minerals limit how precisely their individual contributions can be ranked. The results support investigating a mineral profile associated with leaf colour. They provide little evidence for a reciprocal relationship between leaf colour and magnesium alone. The full panel gave the highest accuracy in the primary comparison. However, the corrected comparison between mineral and phenolic panels across partitions was inconclusive (*p* = 0.489).

### 4.3 Stability, accession ranking and agroecological origin

#### 4.3.1 Sensitivity to training sets and individual accessions

Seed coat colour ranked first for magnesium in 88% of the 50 partitions, but the size of the prediction gain was less certain. Conditional 95% bootstrap intervals ranged from −5.2% to 46.5% for magnesium and from −17.0% to 30.8% for potassium. Both intervals include the possibility that predicting the training mean would perform better. The permutation tests assess whether the observed scores are unusual after breaking the colour–chemistry pairing. The bootstrap intervals describe how the scores vary when accessions are resampled with their predictions fixed. They do not capture all the variation introduced by refitting the models.

Repeated validation partitions reuse the same 51 accessions. Overlapping training sets produce dependent estimates, and small samples can yield substantial uncertainty in cross-validation scores [35, 36]. M231 had the greatest influence on both mineral predictions, making it a priority for repeat chemical analysis. The learning curves continued to rise for magnesium and full-panel leaf classification as training size increased from 12 to 34 accessions (Fig. 14). The next validation set should include more independent accessions, especially those with rare colour combinations.

#### 4.3.2 Accession rankings and colour enrichment

The ranking identifies different candidates for different breeding objectives. M631 and M341 differed by only 0.13 points overall, yet M631 ranked higher for DPPH inhibition and M341 for phenolic assay response. M349 is a candidate for protein evaluation, while M3A ranked first when selection emphasised protein and minerals together. Pessoa et al. used nutritional quality indices and rank sums to select among 43 cowpea genotypes [37]. In our collection, changing the weights changed the leading accession. Reporting the component scores alongside the overall ranking therefore helps breeders choose material for a defined objective (Figs. 15 and 16).

Even among accessions sharing four visible colour traits, M723 had approximately 5.6 times the seed magnesium measured in M130. A practical test would compare colour-guided and random sampling under the same assay budget and measure how often each strategy recovers high-magnesium accessions. Genetic mapping and genomic prediction of cowpea grain mineral concentrations offer complementary ways to investigate inheritance [38].

All four purple-podded accessions entered the DPPH top ten, but only one entered the top five. The top-ten result did not meet the false discovery threshold across 140 tests (*q* = 0.118), and the four accessions came from only two zones (Figs. 17 and 18). Sombié et al. reported variation in antioxidant activity among cowpea seed extracts from Burkina Faso [8]. Zia-Ul-Haq et al. evaluated cowpea seed extracts using several antioxidant assays, including DPPH [39]. Here, colour was scored on the pod and activity was assayed in the seed. A larger sample of purple-podded accessions evaluated on the continuous DPPH scale would help establish whether the association recurs across origins and selection thresholds.

#### 4.3.3 Prediction within and across agroecological zones

The principal uncertainty is how well the predictions will transfer to new material. Adding colour to a model based on zone alone improved prediction of both minerals within the collection. For potassium, however, adding zone to the colour model increased adjusted R² from 43.4% to 57.9% while the reduction in held-out error fell from 16.1% to 10.5% (Fig. 19). Judging the models by their fit to the original accessions would therefore have favoured the poorer predictor.

When each zone was withheld in turn, the reduction in magnesium prediction error remained close to the repeated-validation estimate (25.1% versus 25.6%). The corresponding gain for potassium fell from 16.1% to 4.3%, and balanced accuracy for leaf colour fell from 63.8% to 50.0%. The full chemical profile still exceeded its within-zone permutation expectation (*q* = 0.003). Together, these results suggest that the leaf classification model used information present within zones, some of which transferred poorly to unfamiliar origins.

All accessions grew at one site. Holding out a zone therefore tested transfer across geographic origins within one field experiment. Fiscus et al. linked geographic population structure to differences in trait distributions across a core collection of 2,021 cowpea accessions [40]. Without genotype data, the extent to which ancestry contributed to the patterns observed here remains unknown. In a separate trial across three Brazilian environments, Araújo et al. detected genotype-by-environment interactions for grain iron, zinc and protein [41]. Whether magnesium prediction is equally sensitive to growing conditions remains an open question.

As Roberts et al. emphasise, validation groups should reflect the intended prediction setting [24]. The strongest case for further testing is the use of six organ colours to prioritise accessions for magnesium assays. Trials across sites and seasons, with independent accessions, plot-level measurements and better representation of rare colours, would establish whether this approach improves the recovery of high-magnesium cowpea under breeding conditions.

## 5. Conclusion

This study demonstrated that the predictive value of morphological pigmentation in Ghanaian cowpea (*Vigna unguiculata* (L.) Walp.) depends on the seed chemical constituent and the direction of prediction. Among the 120 associations examined, only leaf colour and seed zinc remained significant after multiple-testing correction. However, combining six organ pigmentation traits improved the prediction of seed magnesium and potassium concentrations, with seed coat and petiole colours contributing most to their respective prediction accuracies. In the reverse direction, seed chemical profiles distinguished leaf colour categories more successfully than the pigmentation categories of the other organs.

Magnesium showed the greatest consistency across agroecological zones of origin, with a 25.1% reduction in prediction error when entire zones were withheld. The comparatively lower predictive performance for potassium and the uncertainty surrounding both mineral predictions underscore the need for independent validation. The occurrence of elevated phenolic acid-equivalent responses across different seed coat colours further demonstrates that restricting germplasm selection to a particular pigmentation category could exclude chemically valuable accessions.

Accessions M631, M341 and M651 emerged as promising candidates for further evaluation based on their combined nutritional and phytochemical scores, while M349 and M3A merit consideration for breeding objectives targeting crude protein and mineral composition.

Overall, integrating morphological pigmentation, seed chemistry and machine learning offers a potential approach to prioritising cowpea germplasm for targeted biochemical evaluation. Future studies should incorporate larger and genetically diverse populations, multi-environment trials, compound-specific chemical analyses and genomic information to establish the reproducibility and genetic basis of these relationships. Such validation could facilitate cost-effective germplasm screening and support the development of nutritionally enhanced cowpea varieties for biofortification programmes in Ghana and other cowpea-producing regions.

## Supporting information

### Supplementary figures

**S1 Fig.** Frequencies and percentages of colour categories for six pigmentation traits in 51 cowpea (*Vigna unguiculata* (L.) Walp.) accessions.

**S2 Fig.** Diversity and evenness of six pigmentation traits in 51 cowpea accessions.

**S3 Fig.** Pairwise associations among six pigmentation traits in 51 cowpea accessions.

**S4 Fig.** Multiple correspondence analysis of six pigmentation traits in 51 cowpea accessions.

**S5 Fig.** Relative variability in seed phenolic compounds, antioxidant activity, mineral concentrations and crude protein content among 51 Ghanaian cowpea accessions.

**S6 Fig.** Distributions and potential outliers in biochemical and nutritional traits among 51 Ghanaian cowpea accessions.

**S7 Fig.** Hierarchically clustered heatmap of Spearman rank correlations among seed chemical traits in 51 Ghanaian cowpea accessions.

**S8 Fig.** Principal component analysis of 20 seed chemical traits in 51 Ghanaian cowpea accessions.

### Supplementary tables

**S1 Table**. Colour-category frequencies and pairwise associations among six pigmentation traits in 51 Ghanaian cowpea accessions.

**S2 Table**. Multiple correspondence analysis of six pigmentation traits in 51 Ghanaian cowpea accessions.

**S3 Table.** Descriptive statistics and variability of 22 biochemical and mineral traits in 51 Ghanaian cowpea accessions.

**S4 Table.** Distributional characteristics, Shapiro–Wilk normality tests and potential outliers for 22 biochemical and mineral traits in 51 Ghanaian cowpea accessions.

**S5 Table.** Pairwise Spearman rank correlations among 20 seed chemical traits in 51 Ghanaian cowpea accessions.

**S6 Table.** Principal component analysis of 20 seed chemical traits in 51 Ghanaian cowpea accessions.

**S7 Table.** Cluster membership, chemical profiles and pigmentation of 51 Ghanaian cowpea accessions grouped by seed chemistry.

**S8 Table.** Univariate associations between six organ pigmentation traits and 20 seed chemical traits in 51 Ghanaian cowpea accessions.

**S9 Table.** Permutational multivariate analysis of seed chemical profiles in relation to organ pigmentation and agroecological zone.

**S10 Table.** Multiple factor analysis of organ pigmentation and seed chemical composition in 51 Ghanaian cowpea accessions.

**S11 Table.** Cross-validated performance of regression models predicting 20 seed chemical traits from six cowpea organ colours.

**S12 Table.** Importance of individual organ colours in predicting cowpea seed magnesium and potassium concentrations.

**S13 Table.** Cross-validated performance of classification models predicting six cowpea organ colours from seed chemical composition.

**S14 Table.** Prediction of seed magnesium and potassium from cowpea pigmentation and of leaf colour from seed chemistry.

**S15 Table.** Sensitivity of seed magnesium, seed potassium and leaf colour predictions to training-set size, data partitioning and individual accessions.

**S16 Table.** Ranking of 51 Ghanaian cowpea accessions by seed protein, mineral composition, phenolic composition and antioxidant activity.

## Supplementary files

Supplementary Methods S1–S18

## ACKNOWLEDGMENTS

HMK RANK and IKA conceived and designed the study. HMK performed the experiments and analyzed the data and drafted the manuscript. RANK and IKA provided critical revisions. All authors read and approved the final manuscript. We gratefully acknowledge the Department of Plant and Environmental Biology at the University of Ghana, Legon, for supporting this research.

## REFERENCES

1. Gonçalves A, Goufo P, Barros A, Domínguez-Perles R, Trindade H, Rosa EAS, et al. Cowpea (*Vigna unguiculata* L. Walp), a renewed multipurpose crop for a more sustainable agri-food system: nutritional advantages and constraints. J Sci Food Agric. 2016;96(9):2941– 2951. doi:10.1002/jsfa.7644

2. Boukar O, Massawe F, Muranaka S, Franco J, Maziya-Dixon B, Singh B, et al. Evaluation of cowpea germplasm lines for protein and mineral concentrations in grains. Plant Genet Resour. 2011;9(4):515–522. doi:10.1017/S1479262111000815

3. Tarawali SA, Singh BB, Peters M, Blade SF. Cowpea haulms as fodder. In: Singh BB, Mohan Raj DR, Dashiell KE, Jackai LEN, editors. Advances in cowpea research. Ibadan: IITA and JIRCAS; 1997. pp. 313–325.

4. Krylova EA, Mikhailova AS, Zinchenko YN, Perchuk IN, Razgonova MP, Khlestkina EK, et al. The content of anthocyanins in cowpea (*Vigna unguiculata* (L.) Walp.) seeds and contribution of the MYB gene cluster to their coloration pattern. Plants. 2023;12(20):3624. doi:10.3390/plants12203624

5. Mohammed H, Jaiswal SK, Mohammed M, Mbah GC, Dakora FD. Insights into nitrogen fixing traits and population structure analyses in cowpea (*Vigna unguiculata* L. Walp) accessions grown in Ghana. Physiol Mol Biol Plants. 2020;26(6):1263–1280. doi:10.1007/s12298-020-00811-4

6. Egounlety M, Aworh OC. Effect of soaking, dehulling, cooking and fermentation with *Rhizopus oligosporus* on the oligosaccharides, trypsin inhibitor, phytic acid and tannins of soybean (*Glycine max* Merr.), cowpea (*Vigna unguiculata* L. Walp) and groundbean (*Macrotyloma geocarpa* Harms). J Food Eng. 2003;56(2–3):249–254. doi:10.1016/S0260-8774(02)00262-5

7. Tsamo AT, Mohammed H, Mohammed M, Ndibewu PP, Dakora FD. Seed coat metabolite profiling of cowpea (*Vigna unguiculata* L. Walp.) accessions from Ghana using UPLC-PDA-QTOF-MS and chemometrics. Nat Prod Res. 2020;34(8):1158–1162. doi:10.1080/14786419.2018.1548463

8. Sombié PAED, Compaoré M, Coulibaly AY, Ouédraogo JT, Tignégré JBDS, Kiendrébéogo M. Antioxidant and phytochemical studies of 31 cowpeas (*Vigna unguiculata* (L. Walp.)) genotypes from Burkina Faso. Foods. 2018;7(9):143. doi:10.3390/foods7090143

9. Lay L, Khan W, Jo H, Kim SH, Kim Y. Genome-wide association study on cowpea seed coat color using RGB images. Mol Breed. 2024;44(12):80. doi:10.1007/s11032-024-01516-2

10. Herniter IA, Muñoz-Amatriaín M, Lo S, Guo YN, Close TJ. Identification of candidate genes controlling black seed coat and pod tip color in cowpea (*Vigna unguiculata* [L.] Walp). G3 (Bethesda). 2018;8(10):3347–3355. doi:10.1534/g3.118.200521

11. Ojwang LO, Dykes L, Awika JM. Ultra performance liquid chromatography–tandem quadrupole mass spectrometry profiling of anthocyanins and flavonols in cowpea (*Vigna unguiculata*) of varying genotypes. J Agric Food Chem. 2012;60(14):3735–3744. doi:10.1021/jf2052948

12. Ojwang LO, Yang L, Dykes L, Awika J. Proanthocyanidin profile of cowpea (*Vigna unguiculata*) reveals catechin-O-glucoside as the dominant compound. Food Chem. 2013;139(1–4):35–43. doi:10.1016/j.foodchem.2013.01.117

13. ElMasry G, Mandour N, Ejeez Y, Demilly D, Al-Rejaie S, Verdier J, et al. Multichannel imaging for monitoring chemical composition and germination capacity of cowpea (*Vigna unguiculata*) seeds during development and maturation. Crop J. 2022;10(5):1399–1411. doi:10.1016/j.cj.2021.04.010

14. Akinmade H, Ben-Israel S, Ryan A, Johnson C, Tharayil A, Arias RO, et al. Genetic dissection of protein content in cowpea using custom-made NIRS equations and GWAS as a model for nutritional breeding and undergraduate research training. G3 (Bethesda). 2026;16(6):jkag088. doi:10.1093/g3journal/jkag088

15. Bonou SI, Dias GF, de Oliveira AMF, Viana PMO, Cavalcante IE, Lucena RAM, et al. Identification of cowpea genotypes by machine learning using digital images of pods and green beans. Horticulturae. 2026;12(9):1178. doi:10.3390/horticulturae12091178

16. International Board for Plant Genetic Resources. Cowpea descriptors. Rome: IBPGR Secretariat; 1983. AGPG: IBPGR/82/80. Full text

17. Horwitz W, editor. Official methods of analysis of AOAC International. 17th ed. Gaithersburg (MD): AOAC International; 2000.

18. 18. Obeng KA. Heritability studies of agronomic and chemical studies in (*Abelmoschus esculentus* (L), Moench). MPhil thesis, Department of Botany, University of Ghana, Legon. 2013.

19. Arab AA. Influence of ecological conditions on the phenolic composition and antioxidant activity of *Thymelaea hirsuta* extracts from two Tunisian regions. Albahit Journal of Applied Sciences. 2026;5(1):30–52. doi:10.65419/albahit.v5i1.116

20. Benedec D, Vlase L, Hanganu D, Oniga I. Antioxidant potential and polyphenolic content of Romanian *Ocimum basilicum*. Dig J Nanomater Biostruct. 2012;7(3):1263–1270.

21. Molyneux P. The use of the stable free radical diphenylpicrylhydrazyl (DPPH) for estimating antioxidant activity. Songklanakarin J Sci Technol. 2004;26(2):211–219. Full text

22. Pedregosa F, Varoquaux G, Gramfort A, Michel V, Thirion B, Grisel O, et al. Scikit-learn: machine learning in Python. J Mach Learn Res. 2011;12:2825–2830. Full text

23. Lundberg SM, Lee SI. A unified approach to interpreting model predictions. Adv Neural Inf Process Syst. 2017;30. Full text

24. Roberts DR, Bahn V, Ciuti S, Boyce MS, Elith J, Guillera-Arroita G, et al. Cross-validation strategies for data with temporal, spatial, hierarchical, or phylogenetic structure. Ecography. 2017;40(8):913–929. doi:10.1111/ecog.02881

25. Benjamini Y, Hochberg Y. Controlling the false discovery rate: a practical and powerful approach to multiple testing. J R Stat Soc Series B Stat Methodol. 1995;57(1):289– 300. doi:10.1111/j.2517-6161.1995.tb02031.x

26. Xiong H, Chen Y, Ravelombola W, Mou B, Sun X, Zhang Q, et al. Genetic dissection of diverse seed coat patterns in cowpea through a comprehensive GWAS approach. Plants. 2024;13(9):1275. doi:10.3390/plants13091275

27. Chen Y, Xiong H, Ravelombola W, Bhattarai G, Barickman C, Alatawi I, et al. A genome-wide association study reveals region associated with seed protein content in cowpea. Plants. 2023;12(14):2705. doi:10.3390/plants12142705

28. Gutiérrez-Uribe JA, Romo-Lopez I, Serna-Saldívar SO. Phenolic composition and mammary cancer cell inhibition of extracts of whole cowpeas (*Vigna unguiculata*) and its anatomical parts. J Funct Foods. 2011;3(4):290–297. doi:10.1016/j.jff.2011.05.004

29. Everette JD, Bryant QM, Green AM, Abbey YA, Wangila GW, Walker RB. Thorough study of reactivity of various compound classes toward the Folin–Ciocalteu reagent. J Agric Food Chem. 2010;58(14):8139–8144. doi:10.1021/jf1005935

30. Mammen D, Daniel M. A critical evaluation on the reliability of two aluminum chloride chelation methods for quantification of flavonoids. Food Chem. 2012;135(3):1365–1368. doi:10.1016/j.foodchem.2012.05.109

31. Belane AK, Dakora FD. Levels of nutritionally-important trace elements and macronutrients in edible leaves and grain of 27 nodulated cowpea (*Vigna unguiculata* L. Walp.) genotypes grown in the Upper West Region of Ghana. Food Chem. 2011;125(1):99–105. doi:10.1016/j.foodchem.2010.08.044

32. Oliveira CF, Silva MG, Silva GN, Ducatti KR, Rocha MM, Reis AR, et al. Agronomic biofortification increases concentrations of zinc and storage proteins in cowpea grains. Agriculture. 2024;14(6):911. doi:10.3390/agriculture14060911

33. Dakora FD, Belane AK. Evaluation of protein and micronutrient levels in edible cowpea (*Vigna unguiculata* L. Walp.) leaves and seeds. Front Sustain Food Syst. 2019;3:70. doi:10.3389/fsufs.2019.00070

34. Strobl C, Boulesteix AL, Kneib T, Augustin T, Zeileis A. Conditional variable importance for random forests. BMC Bioinformatics. 2008;9:307. doi:10.1186/1471-2105-9-307

35. Varoquaux G. Cross-validation failure: small sample sizes lead to large error bars. Neuroimage. 2018;180(Pt A):68–77. doi:10.1016/j.neuroimage.2017.06.061

36. Nadeau C, Bengio Y. Inference for the generalization error. Mach Learn. 2003;52:239–281. doi:10.1023/A:1024068626366

37. Pessoa AMS, Bertini CHCM, Silva ABM, Taniguchi CAK. Selection in cowpea genotypes for nutritional traits. Rev Bras Eng Agric Ambient. 2023;27(6):496–502. doi:10.1590/1807-1929/agriambi.v27n6p496-502

38. Huynh BL, Stangoulis JCR, Vuong TD, Shi H, Nguyen HT, Duong T, et al. Quantitative trait loci and genomic prediction for grain sugar and mineral concentrations of cowpea [*Vigna unguiculata* (L.) Walp.]. Sci Rep. 2024;14:4567. doi:10.1038/s41598-024-55214-2

39. Zia-Ul-Haq M, Ahmad S, Amarowicz R, De Feo V. Antioxidant activity of the extracts of some cowpea (*Vigna unguiculata* (L) Walp.) cultivars commonly consumed in Pakistan. Molecules. 2013;18(2):2005–2017. doi:10.3390/molecules18022005

40. Fiscus CJ, Herniter IA, Tchamba M, Paliwal R, Muñoz-Amatriaín M, Roberts PA, et al. The pattern of genetic variability in a core collection of 2,021 cowpea accessions. G3 (Bethesda). 2024;14(6):jkae071. doi:10.1093/g3journal/jkae071

41. Araújo MS, Aragão WFL, Santos SP, Freitas TKT, Saraiva VC, Damasceno-Silva KJ, et al. Evaluation of adaptability and stability for iron, zinc and protein content in cowpea genotypes using GGE biplot approach. Heliyon. 2022;8(12):e11832. doi:10.1016/j.heliyon.2022.e11832

